# Microregional Genetic Networks and Continuity of Sarmatian Communities at the Western Edge of Barbaricum

**DOI:** 10.64898/2026.12.04.771319

**Authors:** Veronika Csáky, Valéria Kulcsár, Bea Szeifert, Balázs Gusztáv Mende, Kristóf Jakab, Botond Heltai, Tamás Hajdu, Ivett Kővári, István János, István Major, Anna Szécsényi-Nagy

**Affiliations:** Institute of Archaeogenomics, Research Centre for the Humanities, ELTE, Budapest, Hungary; MTA-ELTE HTK Lendület “Momentum” Bioarchaeology Research Group, Budapest, Hungary; Department of Archeology, Faculty of Humanities and Social Sciences, University of Szeged, Szeged, Hungary; Doctoral School of Biology, Eötvös Loránd University, Budapest, Hungary; Department of Biological Anthropology, Institute of Biology, Faculty of Science, ELTE, Budapest, Hungary; Centre for Applied Bioanthropology, Institute for Anthropological Research, Zagreb, Croatia; International Committee of the Red Cross, Geneva, 1202, Switzerland; Institute of Environmental and Natural Sciences, University of Nyíregyháza, Nyíregyháza, Hungary; ATOMKI, HUN-REN Institute for Nuclear Research, Debrecen, Hungary

**Keywords:** Sarmatian, Hunnic period, population continuity, Carpathian Basin, irregular burials

## Abstract

**Background:** This study presents an archaeogenetic investigation of 3rd–4th century Sarmatian and 5th century Hunnic-period communities from the Pest Plain region of the Central European Carpathian Basin. The aim of our research is to explore the origin, genetic structure, interaction networks, and continuity into the Hunnic period of communities from three sampled Sarmatian sites, based on the analyses of 51 whole genomes.

**Results:** Our results show that the Pest Plain Sarmatian groups were genetically relatively homogeneous and closely related to previously described Sarmatian populations of the Great Hungarian Plain. Their gene pool consisted primarily of local Iron Age European and steppe Sarmatian-related components. Identity-by-descent haplotype sharing analyses revealed close biological connections between the investigated sites, indicating intensive microregional interaction networks. In contrast, the genetic composition of the 5th-century individuals displaying Hunnic-period characteristics was more heterogeneous: alongside individuals with local Sarmatian ancestry, we identified persons with Inner Asian, Near Eastern, and Northern European affinities. Several Hunnic-period individuals showed genetic continuity with the studied earlier Sarmatian population, suggesting that local communities persisted into the Hunnic period, along with the new genetic influxes. We find genetic evidence that people, buried in a non-standard manner, belonged to the same biological community as those resting in regular graves.

**Conclusion:** This microregional study demonstrates the importance of fine-scale research and highlights how it can complement large-scale studies based on sparse sampling.

## Background

According to historical sources, the Sarmatians – horse-riding nomadic groups speaking an Iranian language related to that of the Scythians – migrated from the eastern European steppe into the Carpathian Basin during the 1st century CE, where they remained the dominant population of the Great Hungarian Plain until the arrival of the Huns in the 5th century (1). In this new environment, they adapted to changing natural and political conditions, becoming long-term neighbors of Germanic tribes to the north, as well as peoples of three Roman provinces: Pannonia to the west, Dacia to the east, and Moesia to the south. The various tribes grouped under the collective term “Sarmatians” (including the Iazyges, Roxolani, and Alans) alternated between being reliable trading partners and formidable enemies of the Roman Empire.

Over time, the immigrant Sarmatians underwent significant lifestyle changes, transitioning from nomadic pastoralists to settled agricultural communities of the Great Hungarian Plain. Their burial customs and material culture also evolved, showing marked differences from those of their steppe relatives (2). These changes were influenced both by the altered environmental conditions and by the proximity of Roman provincial territories. Archaeological evidence from numerous settlements and cemeteries suggests that Sarmatian communities continued to exist in the central Carpathian Basin for a considerable time even after the Hunnic settlement in the Great Hungarian Plain in the first decades of the 5th century (1).

To date, approximately fifty ancient genomes associated with pre-Scythian, Scythian, and Sarmatian populations (ca. 800 BCE – 4th century CE) have been published from the Ural region and the Eurasian steppe across eight studies (3–10). Most steppe-focused studies address Sarmatians only marginally, and only a few examine them explicitly within the broader framework of Iron Age nomadic populations. These works suggest distinct genetic origins for Scythians and Sarmatians (10) and report genetic continuity of Sarmatian groups in the Southern Ural region (8). Sarmatian populations of the Carpathian Basin have been examined in detail in three studies so far (11–13). These studies generally describe them as a relatively homogeneous population composed primarily of local (understood here as population existed in the area in the Iron Age, with dominant European ancestry) and steppe-derived Sarmatian genetic components. The large-scale study by Schütz et al. (12), analyzing 156 genomes from the 1st–5th centuries CE, collected from sites across the Carpathian Basin and present-day Romania, concluded that these Sarmatians – especially those from the early phase – were partly descended from steppe populations originating in the Ural and Kazakhstan regions. Beyond the main migration wave in the 1st century, two additional influxes were also proposed during the Sarmatian period – one possibly from Northwestern Europe and another from the eastern steppe associated with a genetically distinct East Asian population – highlighting the complexity of population movements (12). However, due to the limited representation of eastern–western contact zones (only 14 Sarmatian samples are available from present-day Romania), these interpretations remain partly preliminary. The study also suggested that present-day Romania may have functioned as a “bridge” during their westward migration, and it identified genetic continuity of Sarmatians in the Great Hungarian Plain during the Hunnic period. In contrast, Traverso et al. (13) argued that in the Upper and Middle Tisza region, the arrival of the Huns led to the disappearance of Sarmatian populations, leaving no detectable genetic legacy in subsequent centuries.

While Schütz et al. (12) aimed to cover a broad geographic and chronological range, and Traverso et al. (13) investigated the Tisza region, the present study focuses on a central Carpathian Basin micro-region, seeking to reconstruct local population dynamics and relationships among communities and grave groups. Specifically, it addresses whether nearby but distinct sites were biologically connected or isolated, and whether differences in burial practices can be detected at the genetic level (e.g. the people buried in a non-standard manner belonged to the same community as those resting in regular graves).

The human remains analyzed in this study were excavated during rescue excavations (2001–2005) preceding the construction of the M0 motorway around Budapest (Fig. 1). At Üllő, Site 5 on the Pest Plain, grave groups likely served as the burial ground of a large 3rd–4th century pottery production center located at the same site. At Ecser, Site 7, situated a few kilometers away within the same region, both a 3rd–4th century settlement and its associated cemetery were uncovered. Radiocarbon dating of eight graves (see Supplementary text, Chapter 4, Table S1) indicates dates from the second half of the 4th century to the first half of the 5th century, although these burials do not exhibit characteristic Hunnic features, supporting the hypothesis of Sarmatian cultural continuity.

**Figure 1.**
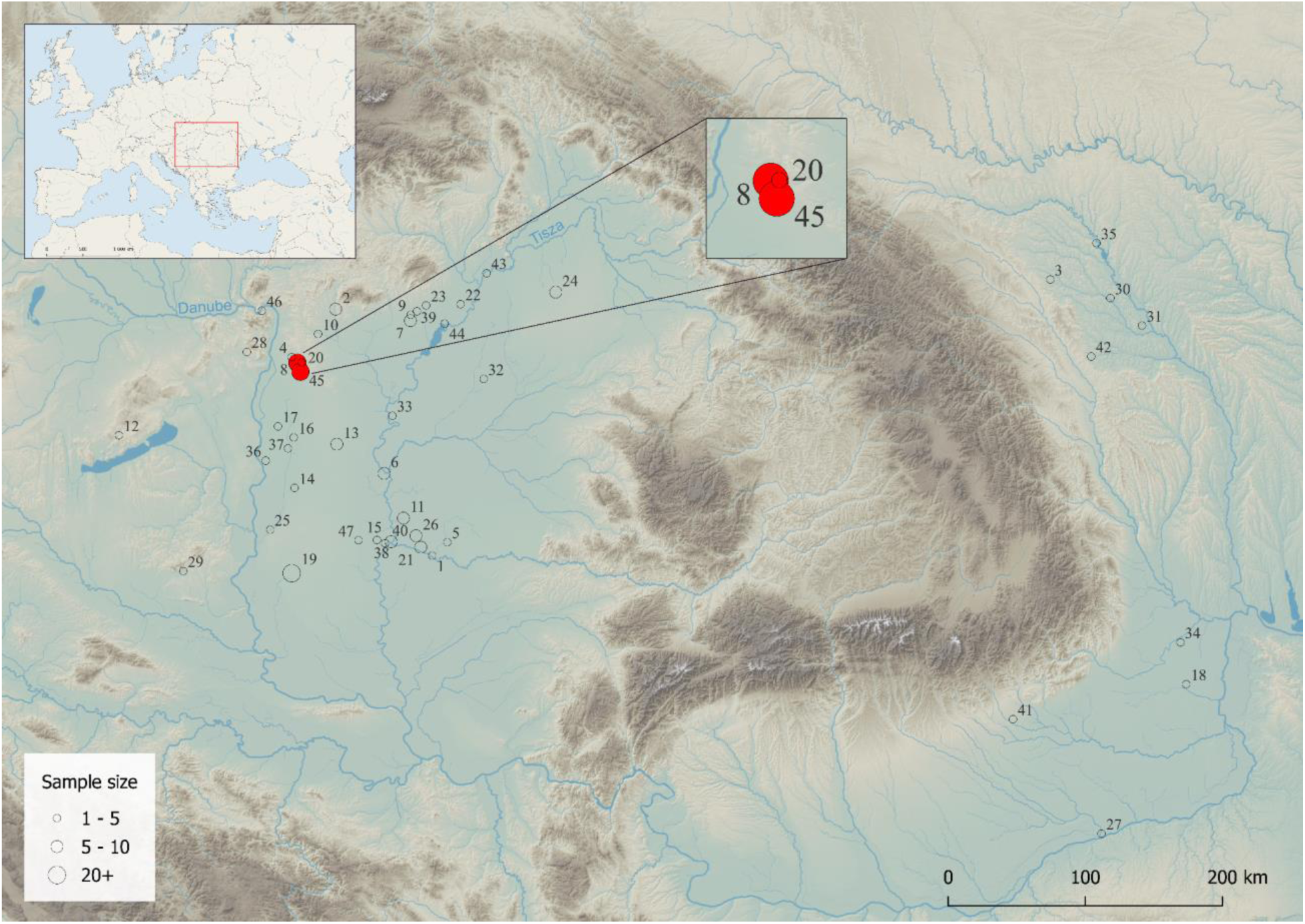
Sarmatian archaeological sites in the Carpathian Basin with available genetic data. Circle sizes indicate genetic sample sizes. The sites investigated in the present study are highlighted in red, the black hollow circles are published by Schütz et al. (12). 1) Apátfalva, 2) Apc, 3) Botoșani, 4) Budapest XVII., 5) Csanádpalota, 6) Csongrád, 7) Dormánd, **8) Ecser**, 9) Füzesabony, 10) Hévízgyörk, 11) Hódmezővásárhely, 12) Kapolcs, 13)Kecskemét, 14) Kiskőrös, 15) Kiskundorozsma, 16) Kunadacs, 17) Kunszentmiklós, 18) Lișcoteanca, 19) Madaras, **20) Maglód**, 21) Makó, 22) Mezőcsát, 23) Mezőkövesd, 24) Nagykálló, 25) Nemesnádudvar, 26) Óföldeák, 27) Oltenița, 28) Páty, 29) Pécs, 30) Pogorăști, 31) Probota, 32) Püspökladány, 33) Rákóczifalva, 34) Râmnicelu, 35) Ripiceni, 36) Solt, 37) Szabadszállás, 38) Szeged, 39) Szihalom, 40) Tápé, 41) Târgșor, 42) Târgu Frumos, 43) Tiszadob, 44) Tiszavalk, **45) Üllő**, 46) Visegrád, 47) Zákányszék. (The map was created for this study using Qgis v.3.40, see section Material and methods).

In addition, this study includes 12, archaeologically determined Hunnic-period graves (dated to the first half to mid-5th century CE) from Üllő, Site 5 and 9, Ecser, Site 6, and Maglód, Site 1 sites within the same micro-region. The Hunnic period category was defined based on distinct burial rites (e.g., northward orientation instead of southwards), characteristic artefacts (so-called nomadic mirrors, bird-headed buckles, bronze trinklets, polyhedric earrings, and chip-carved brooches), and a later, Hunnic-period chronology. In most cases, these graves were dug into structures (pits, houses) within the Sarmatian settlement that were either partially or not yet filled in. The Hunnic-period burials are extremely scattered, sometimes located hundreds of metres apart. It is conceivable that the inhabitants had not yet left the Sarmatian village when these burials took place, but had only moved away from the part of the settlement where the Hunnic-period graves were dug into the structures that had not yet been filled in. In this regard, it should be noted that it is unclear how long the settlements at Üllő and Ecser existed, and certain types of objects found in the graves also suggest that Sarmatians were still living and being buried here at the beginning of the 5th century.

This information allows us to investigate whether close biological connections existed between Sarmatian communities and Hunnic-period populations, and whether remains from these archaeologically distinct periods represent continuity or the presence of new, foreign populations. Beyond the micro-regional analysis of Sarmatian groups from the western frontier of the Barbaricum, the study also aims to explore their origins and connections within the Carpathian Basin in the broader context of previously published data on steppe nomadic populations.

## Results and Discussion

A total of 51 human DNA samples from Pest County/the Pest Plain (present-day Hungary) were analyzed (Fig. 1), dating to the 3rd–4th centuries CE. We applied whole-genome shotgun sequencing (up to 1.8 coverage) and, for 15 poorly preserved samples, genomic capture targeting approximately 1.4 million SNPs (Twist Bioscience; see Material and methods and Table S1). The average endogenous DNA content was 71% (51-90%), and the mean number of non-missing SNPs on the 1240k panel was 628,000 (116,675-1,020,189), while on the 2M_compatibility panel (14) was 629,000 (109,869-1,002,680) (Table S1). Based on archaeological evidence, the new results were evaluated in two groups: Sarmatian communities (3rd–4th centuries) and the Hunnic-period communities (5th century) (see Table S1).

### Genetic diversity of the Sarmatians

The examined burial communities associated with the Sarmatian horizon of the 3rd–4th centuries CE display a relatively homogeneous genetic profile, both at the Ecser, Site 7 (n = 25) and the Üllő, Site 5 (n = 14). In principal component analysis (PCA), with samples projected onto present-day West Eurasian populations, most individuals cluster together and exhibit a Central European genetic profile with a slight eastward shift compared to the local Iron Age populations (e.g. Czechia_IA and Hungary_IA), similar to the 2nd–4th century Sarmatians described by (12) (hereafter referred to as “Carpathian Basin Great Hungarian Plain (CB-GHP) Sarmatians”) (Fig. 2a).

**Figure 2.**
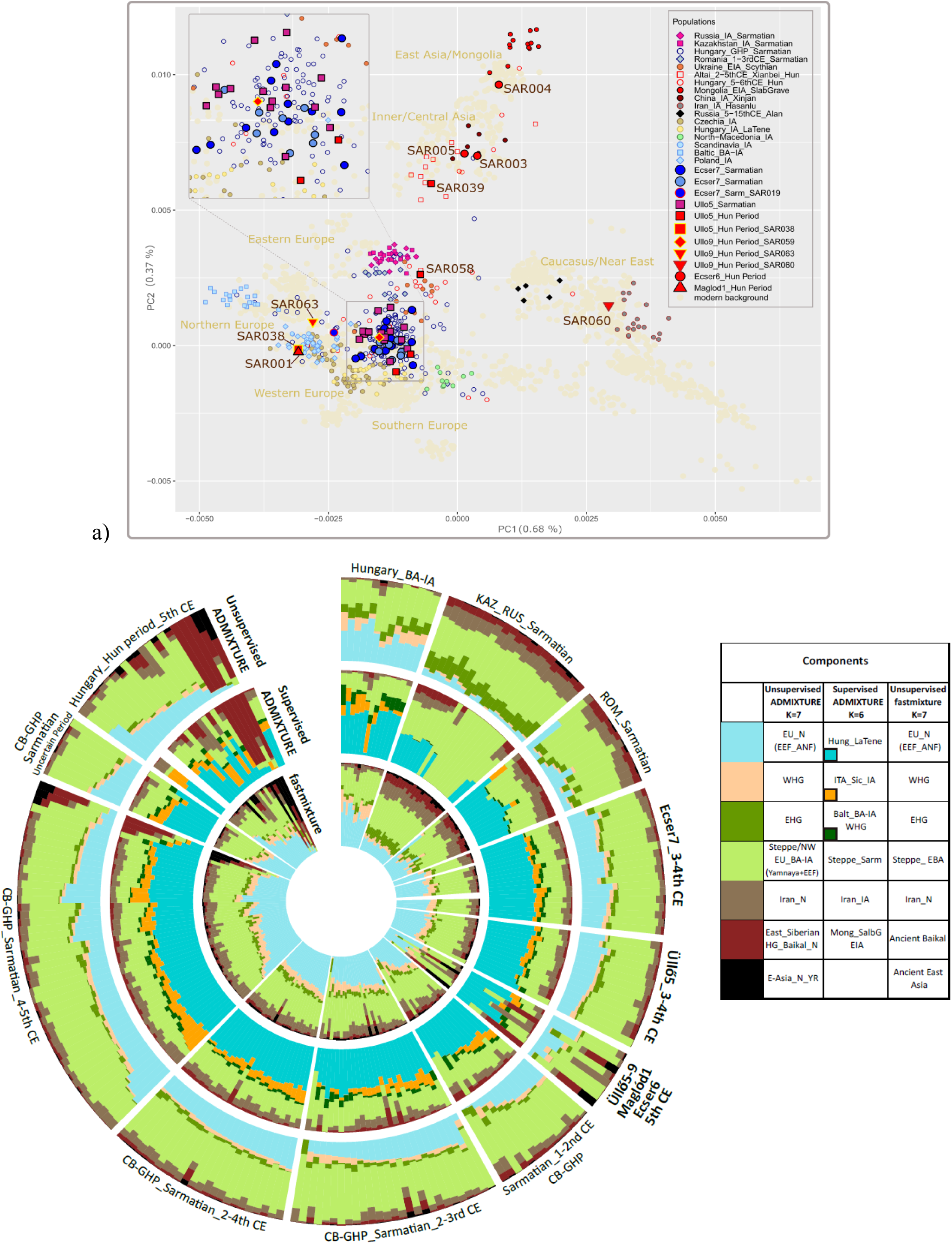
a) Principal component analysis (PCA) along PC1 and PC2, projected onto modern European genotypes (highlighted in yellow). b) ADMIXTURE analyses of the Sarmatian and Hunnic period individuals: the unsupervised ADMIXTURE (K=7) and the supervised ADMIXTURE (K=6) were performed using the 1240k dataset, while the unsupervised fastmixture (K=7) was conducted using the 2M_compatibility SNP panel. See also the detailed graphs on Supplementary Figs. S6-S8.

Results from both unsupervised/supervised ADMIXTURE and fastmixture analyses (Fig. 2b), as well as *f*_3_ statistics and qpAdm modeling, indicate that the genetic component proportions at the Ecser, Site 7 closely resemble those observed at Üllő, Site 5 and to the majority of the CB-GHP Sarmatians(12).

It can also be stated that the studied Sarmatian individuals differ slightly from local Iron Age populations of the Carpathian Basin, which are primarily represented by groups associated with the La Tène and Hallstatt cultures from Central Europe (present-day Czechia, Slovakia and Transdanubia - Western Hungary) (see Table S2 and S3). These differences are clearly observable in the both ADMIXTURE analyses, where the proportions of certain genetic components vary as detailed below.

In the unsupervised ADMIXTURE analysis (K = 7), using only shotgun genomes (see section Materials and Methods), and in the unsupervised fastmixture (K = 7) this distinction is mainly reflected in the additional presence of the East Siberian hunter-gatherer/Baikal Neolithic component (East_Siberian_HG/Baikal_N), as well as a more pronounced contribution of the Iran_N component (associated with Neolithic Iranian populations) in the Pest Plain Sarmatians (Fig. 2b; Supplementary Fig. S6 and S7; Table S2 and S4). In the supervised ADMIXTURE analysis (K = 6), where the model is based on six predefined Iron Age source populations (see Fig. 2b, Fig. S8.; Table S3), the studied Sarmatians are genetically distinguished from local populations (represented by Hungarian and Czechian Bronze Age (BA)-Iron Age (IA) samples) primarily by the additional minor presence of a component characteristic of the Mongolian Slab Grave culture (Mong_SlabG), along with higher proportions of the Steppe Sarmatian (Steppe_Sarm) and Iron Age Iranian (Iran_IA) components. These observed results suggest differences between the local Iron Age populations and the investigated Sarmatians.

### Genetic affinities of Sarmatian communities

Based on the significant results of the *f*_3_ statistics (Z-score > 60; Table S5), the studied group (3rd–4th century individuals from the Ecser, Site 7 and Üllő, Site 5) shows overall greater genetic affinity to European Iron Age populations, including representatives of the Central European Hallstatt and La Tène cultures (see Table S5 and Fig. S9). To a lesser extent, they share alleles with Steppe and Caucasus-associated populations, including Sarmatians from Kazakhstan and the southern Ural region, Iron Age populations of the North Pontic steppe, and Iron Age Iranian and Alan groups. The lowest level of affinity is observed with Inner Asian populations among the tested groups (Fig. S9). It should be noted that the European and steppe Iron Age populations used in *f*_3_ may themselves share common ancestral components (e.g., Neolithic-related ancestry), making it difficult to clearly distinguish between the contributions of different steppe sources and potentially resulting in apparent affinities of the studied samples to multiple groups. The limited availability of genetic data from Iron Age Scythian cultural context in Hungary (3,15) further contributes to this gap in our understanding.

The qpAdm modeling (Fig. 3) allows the genetic ancestry of a given population or individual to be reconstructed as a mixture of predefined source populations. According to these results, five individuals from the Ecser, Site 7 (SAR012, SAR017, SAR019, SAR020, SAR036) and two from the Üllő, Site 5 (SAR043 and SAR055) can be directly modeled as deriving entirely from early CB-GHP Sarmatians (12) (dated to 1st–2nd centuries CE using a revised chronology, see Table S11).

**Figure 3.**
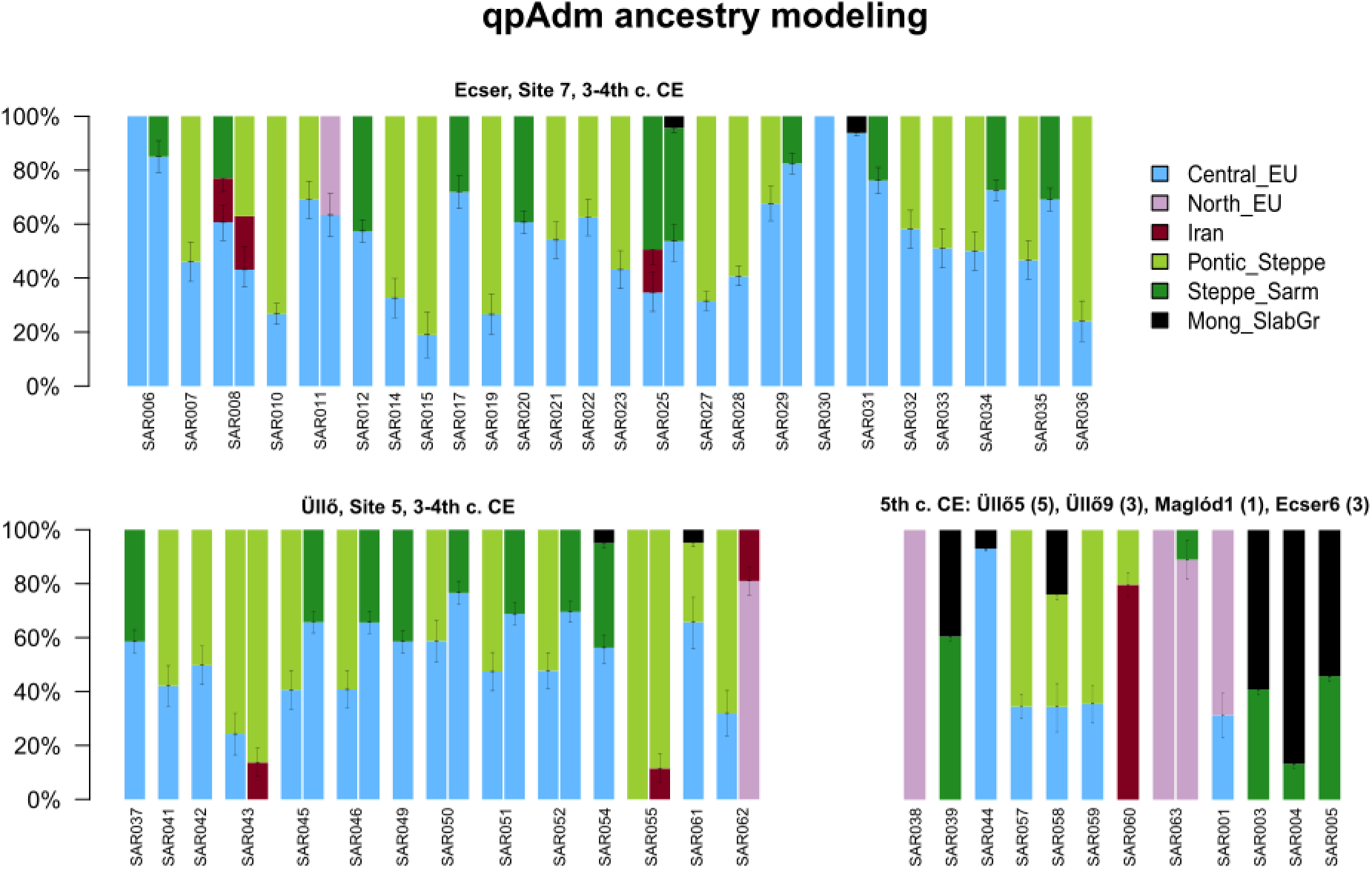
qpAdm modeling of the newly presented samples. Where multiple models provided an acceptable fit to the data, they are shown side by side. Details are provided in Table S6.

Most of the remaining Sarmatians from Ecser, Site 7 and Üllő, Site 5 can be modeled as a two-way mixture between a Central European source and a steppe-related source (Table S6). However, it is difficult to determine precisely which steppe population contributed this ancestry, as the samples show similarly significant affinities to both North Pontic Iron Age groups (16) and Sarmatians from the southern Ural/Kazakhstan region (3,8,9). It is likely that these steppe gene pools partially overlap with one another. Therefore, given their overlapping genetic affinities, we treat these components collectively as a steppe-related source category.

An exception is the SAR030 sample (a 20–23-year-old female from mass grave 5519/3), which can be modeled using a single source population, namely individuals associated with the La Tène culture from Transdanubia (Hungary).

The results of *f*_3_ and qpAdm are consistent with the ADMIXTURE results, each indicating local and steppe-related components as the main sources. It is noteworthy that these phenomena do not necessarily provide evidence for direct migration from these territories (e.g. Steppe and/or Inner-Asia), but rather highlight the differences relative to the local Iron Age populations.

### The 5th-century population of the Pest Plain with Hunnic-period cultural characteristics

In contrast to the Sarmatian graves analyzed, samples from the 5th-century graves - from Ecser, Site 6 (three graves, all displaying 5th-century archaeological characteristics), Üllő, Site 9 (three of four graves in total), Maglód, Site 1 (one grave; of the two 5th-century graves, the other one was poorly preserved), and the previously discussed Üllő, Site 5 (five of six graves were analyzed) - represent a much more heterogeneous and diverse composition, with individuals of varied genetic backgrounds (see Figs. 2 and 3). A detailed site-by-site description is provided in the Supplementary Text (Chapter 1).

Of the 12 analyzed samples with Hunnic-period features, three from the Üllő sites show similar ancestry composition to the 3rd–4th century Sarmatians (SAR044, SAR057, SAR059, ADMIXTURE and qpAdm). Among the others, in addition to five outliers with eastern genetic profile (three from Ecser, Site 6 and two from Üllő, Site 5), individuals with Northern European affinity (one from Maglód, Site 1 and the Üllő, Sites 5–9; e.g., SAR001, grave 1068; SAR038, grave 959, SAR063, grave 839) and Near Eastern/Iranian affinity (SAR060, grave 793, Üllő, Site 9) are also present in the Hunnic period (see Figs. 2 and 3). These patterns are consistently supported by all applied statistical analyses (PCA, supervised and unsupervised ADMIXTURE, *f*_3_, qpAdm).

At the Ecser, Site 6 site, the three analyzed individuals form a family unit (mother–daughter–son) and all display Inner Asian genomic composition (Tables S3 and S6). These individuals were genetic outliers with varied ancestry profiles, but this does not necessarily mean that they migrated into the Carpathian Basin during the period under discussion.

Gnecchi-Ruscone et al. (17) likewise reported Hunnic-period northern and southern European outliers, as well as an individual with Caucasus-related affinity (NEP2, Budapest, Népfürdő Street). Based on the qpWave analysis of SAR060 and NEP2, the hypothesis that the two individuals share the same ancestry structure relative to the outgroups used for qpAdm is however strongly rejected (p=0.0000654, see Table S6). Moreover, these differences are reflected in the ADMIXTURE analyses too, where the Steppe components are more pronounced in the NEP2 sample.

### Network of Sarmatian and Hunnic-period communities

The network analysis of identity-by-descent (IBD) autosomal haplotype sharing (>10 cM connections; see Table S7, S8 and Methods) reveals that the studied individuals are connected not only to Sarmatian populations of the Great Hungarian Plain within the Carpathian Basin -both in the Danube–Tisza Interfluve and east of the Tisza river (12,13) - but also to several steppe Sarmatian groups from the Black Sea region, the southern Ural area, and the Kazakh steppe.

Notably, the two 3rd–4th century cemeteries examined (Ecser, Site 7 and Üllő, Site 5) show strong interconnections (min. 12 IBD links ranging between 12–81 cM sum IBD), supporting the interpretation that they may have belonged to the same biological community. Considering the 5th-century period, an individual from Üllő, Site 9 (SAR059) suggests continuity of the 3rd–4th century Sarmatian population, as he shares IBD segments with individuals from both Ecser, Site 7 (>12 cM) and Üllő, Site 5 (>23 cM). Another individual from the 5th-century Üllő, Site 5 (SAR044) also displays connection to the 3rd–4th century Ecser, Site 7 (>11 cM). Only these two samples from the Hunnic period were suitable for the IBD network and both suggest population continuity of the Sarmatians within this micro-region.

Normalized IBD sharing quantifies the relative extent of IBD sharing between populations, providing a measure of their genetic connectedness while accounting for differences in population size and sampling density. Applied to investigated sites, it revealed pronounced microregional links – as this normalized IBD sharing ratio reaches the highest level among themselves (see Table S8 and Fig. S11). Furthermore, it determined a strong Inner Asian connection system at 5th-century Ecser, Site 6.

The studied 3rd–4th century Sarmatian individuals also show additional connections to broader European populations, as well as to steppe Sarmatian groups. These findings indicate that this community did not live in isolation but likely mixed with local and incoming elements and partially persisted over time, as further supported by >10cM IBD connections with Avar-period and other Migration Period populations (Fig. 4).

**Figure 4.**
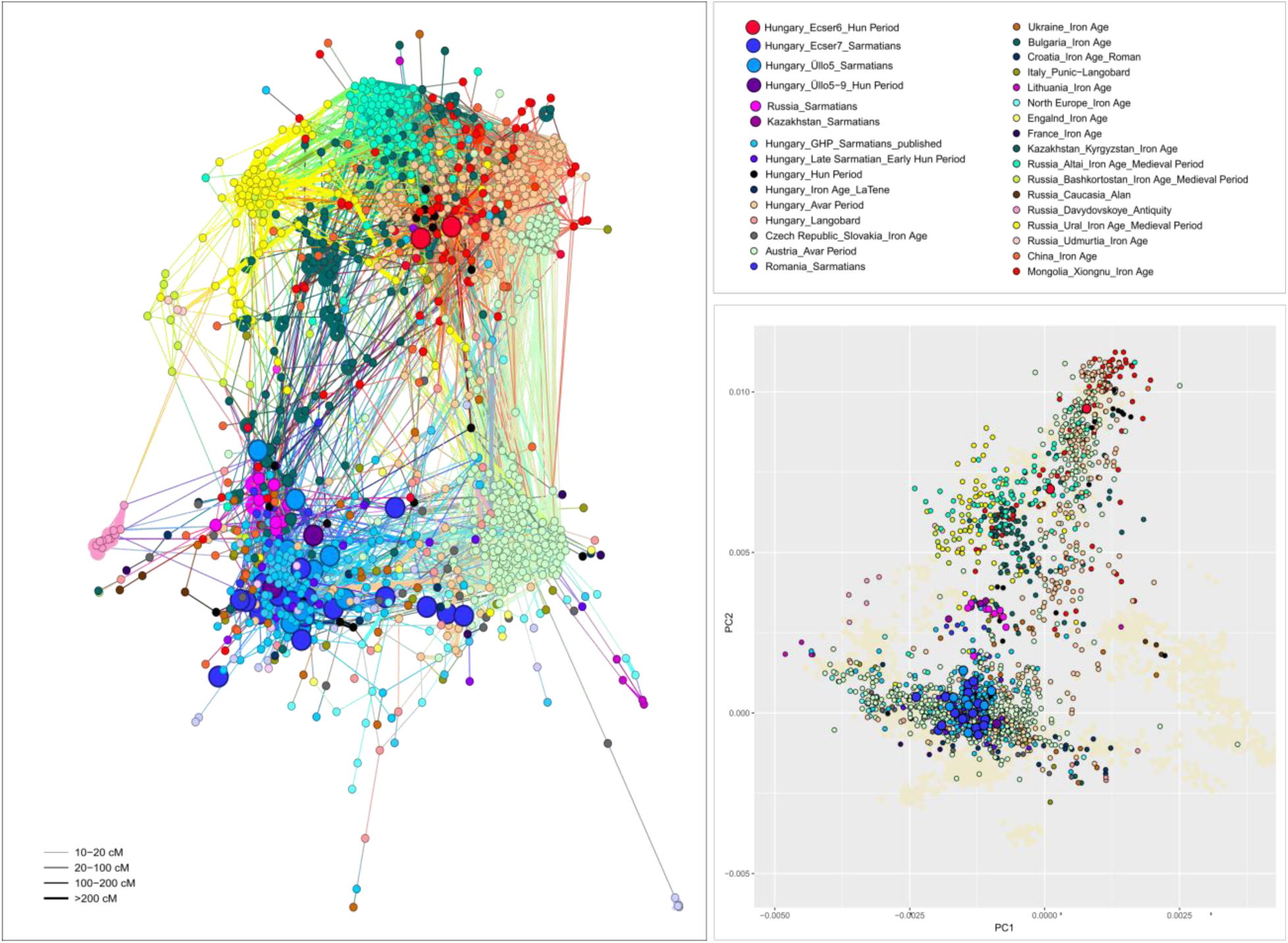
IBD-based network of relationships among the studied individuals, visualized using the Gephi ForceAtlas algorithm. Edges represent IBD segments >10 cM. Line thickness correlates with the length of total shared IBD, while nodes represent individual samples. Samples of this study are enlarged (A). PCA represents samples on the IBD network, displaying principal components 1 and 2(B).

### Biological relatedness

Several first- and second biological relationships were detected, especially within the investigated sites, which are discussed in detail in the Supplementary Text (Chapter 2). Here, we highlight two noteworthy cases (see also in Table S10).

One example comes from the Ecser, Site 6, where we identified a mother of eastern (likely Inner Asian) origin and her two children (a 6–8-year-old daughter and a 3–4-year-old son, SAR003-4-5 samples). The children display Steppe Sarmatian and Iron Age Iranian components (see the supervised ADMIXTURE Fig. S8) that are entirely absent in the mother, supporting the contribution of a steppe-derived paternal lineage. Another case is a pedigree uncovered in a mass grave at the Ecser, Site 7: grave 5519 contained four individuals, three of whom –buried in a non-normative manner– belonged to a single family: SAR028 (a 2.5–4-year-old boy), SAR029 (a 35– 50-year-old male, the father), and SAR030 (a 20–23-year-old female, the mother). In addition, the same mass grave contained a 35–45-year-old male (SAR031, grave 5519/4), also buried in a non-normative manner. This individual was genetically distinct from the nuclear family but exhibited second-degree relationships with two individuals buried elsewhere in the same cemetery. SAR006 was a four-year-old girl whose remains were recovered from a circular ditch feature (grave 147). SAR033 was an adult woman buried at a considerable distance from both the cemetery core and the mass grave (grave 7096) (Fig. S1a).

A common feature of Sarmatian burials in the Great Hungarian Plain is the presence of circular or square ditches with entrances surrounding the graves, a practice already known from the Eastern European steppe and likely associated with burial mounds(18). The social, biological or other factors underlying the presence or absence of such grave markers remain unclear. One of the key questions addressed in this study is the nature of biological relationships between individuals buried in marked or unmarked graves. We detected close relationships between individuals buried in different contexts (see Tab. 1 and also Fig. S1a).

**Tab. 1:** Second degree relatednesses between individuals in different types of burials at Ecser, Site 7. Each pair of related individuals is listed once. When an individual has multiple relatives listed, that individual’s cell spans the corresponding rows.

| **Related Sample I** |  |  |  | **Related Sample II** |  |  |  |
| **ID I** | **Feature** | **Anthropological Age** | **Burial context** | **ID II** | **Feature** | **Anthropological Age** | **Burial context** |
|---|---|---|---|---|---|---|---|
| **SAR012** | 493 | 1–2-year-old boy | marked grave | **SAR025** | 3418 | 35–40-year-old female | within a ditch-enclosed marked grave |
| **SAR014** | 1353 | 61–70-year-old female | buried in a strongly contracted position, in a rectangular grave pit (in a settlement feature) | **SAR011** | 481 | 65–70-year-old female | unmarked grave |
|  |  |  |  | **SAR019** | 2000 | 23–40-year-old female | unmarked grave |
| **SAR034** | 2426 | 50–65-year-old male | grave with coffin at the center of a ditch-marked grave | **SAR017** | 1900 | 6–9-year-old boy | unmarked grave at some distance |
| **SAR031** | 5519/4 | 35–45-year-old male | mass grave | **SAR033** | 7096 A | 35–50-year-old female | burial located at a considerable distance from both the cemetery and the mass grave |
|  |  |  |  | **SAR006** | 147 | 4-year-old girl | circular ditch enclosure (grave goods: earrings, a necklace of glass beads, bracelets made of carnelian and glass beads |
| **SAR010** | 480 | 3–4-year-old girl | buried next to SAR006 within a circular ditch (grave goods: bronze bracelets, a torc, a brooch, an axe-pendant) |  |  |  |  |

One interesting second-degree relationship was identified at the 5th-century Üllő, Site 5 site between SAR057 (an individual with local Sarmatian genetic characteristics) and SAR058 (an individual with a pronounced Inner Asian component). This close biological relationship between individuals with distinct ancestry profiles provides further evidence of admixture in this microregion during the 5th century.

### Genetic outliers and burial variation in the Sarmatian communities

Schütz et al. (12) proposed multiple migration events or influxes during the Sarmatian period, including one from Northern Europe, although these interpretations are based on limited occurrence (n=4) of this genetic profile. In the populations we analyzed, genetically non-local individuals are likewise present at the sites of Maglód 1 and Üllő, Sites 5–9. However, we interpret these cases as genetic outliers, rather than evidence of new migration influxes: SAR001 (Maglód, Site 1, grave 1068, a 16–18-year-old female with cranial deformation), SAR038 (Üllő, Site 5, grave 959, a 40–80-year-old male, buried in a contracted position in a pit grave), and SAR063 (Üllő, Site 9, grave 839, a 66–75-year-old female) all exhibit 80-90% of Northern European genetic ancestry (Table S6). Additionally, hapROH analysis (19) suggests that SAR038 may have originated from a close-kin union (sum_roh>20 = 25.4, see Table S9 and Fig. S10). Notably, he was buried in a contracted position in a pit grave, deviating from the typical burial practice.

In archaeological research, burials placed in settlement features or refuse pits (so-called non-normative or “deviant” burials) have often been associated with individuals –sometimes interpreted as outsiders– who were marginalized or excluded from their communities(20). Such interpretations are typically based on differences in body position, grave type, or burial location compared to normative funerary practices.

Although the one case described above (the SAR038 sample) may support this interpretation, as this individual was indeed outlier (at least in genetic terms), recent research has challenged this assumption. It has emphasized that non-normative burial practices do not necessarily reflect social exclusion of foreigners but may instead be linked to ritual, familial, or other factors (21,22). This alternative explanation is also supported by our data: several non-normatively buried individuals (interred in refuse pits) genetically belong to the same Sarmatian population demonstrated by their similar genomic composition (e.g. individuals buried in pit graves: adult women (SAR014, SAR021, SAR023, SAR027), males (SAR022, SAR032) and 3-years old boy (SAR020), see Figs. 2-3.). Moreover, second-degree genetic relatednesses were identified between individuals from non-normative and normative burials at the Ecser, Site 7, as described in detail in the previous section “Biological relatedness” (Tab. 1) and also in the Supplementary text S2 (see also the Fig. S1a). These observations suggest that individuals treated differently in burial practices could nonetheless have been members of the same community of the investigated cemeteries.

### Conclusions

As known from the historical, and/or archaeological sources, and previous archaeogenetic studies, the Sarmatians expanded westward from Eastern European Steppe until the Carpathian Basin, where admixture with local European populations led to a dilution and shift of their genetic profile toward a more European character, which was subsequently transmitted to later populations. The examined Sarmatian cemeteries dating to the 3rd–4th centuries CE do not represent a newly arriving population. Rather, they align with the findings of Schütz et al. (12), indicating that these groups were descendants of Sarmatians originating from the steppe who had mixed with local populations during the 1st-2nd centuries and did not live in biological isolation. Several of the analyzed individuals can be directly traced back to Sarmatians of the 1st–2nd centuries CE who had already settled in the Great Hungarian Plain, particularly in the Danube–Tisza Interfluve.

Multiple IBD connections between the two 3rd–4th century cemeteries (Ecser, Site 7 and Üllő, Site 5) indicate also that these groups were not separate populations within this micro-region but were biologically interconnected. Although no first- or second-degree relatives have yet been identified between the two cemeteries (which can be a consequence of selective sampling), the observed IBD patterns suggest broader biological links between their burial communities. Together with the absence of genetic signs for consanguinity, isolation, or population bottlenecks, these results indicate that the communities were neither small nor biologically isolated.

Traverso et al. (13) describe a major transformation in the Sarmatian population of the Tisza region, suggesting that the arrival of the Huns led to the migration of Sarmatians from the Middle Tisza area, as no genetic traces of them persisted in subsequent centuries. In contrast, the cemeteries analyzed in this study indicate population continuity into the 5th century within this microregion. Here, the Hunnic-period individuals, who are genetically distinct from the local population, did not appear to displace but instead mixed with the local population (as evidenced at Üllő, Site 5). Our findings are in line with Schütz et al. (12), who also reported the persistence of Sarmatians during the Hunnic period.

## MATERIALS and METHODS

### Materials

We sampled 61 human remains (preferably petrous bones) from five Sarmatian and Hunnic period sites: Maglód, Site 1 (n = 2), Ecser, Site 6 (n = 3), Ecser, Site 7 (n = 30), Üllő, Site 5 (n = 23) and Üllő, Site 9 (n = 3) (see Table S1). Of these, ten samples were assessed as failed after the shallow shotgun sequencing.

The selection of the 61 samples was primarily guided by archaeological criteria. Priority was given to individuals originating from: (1) circular ditch burials, (2) graves located in the vicinity of circular ditch features, (3) non-normative burials, and (4) Hunnic-period graves. However, these selection criteria could not be applied consistently in all cases due to the generally poor preservation of the skeletal material and the limited availability of samples suitable for ancient DNA analysis.

### Ancient DNA Laboratory Work

Laboratory work was conducted under sterile conditions in a dedicated ancient DNA facility at the Institute of Archaeogenomics, ELTE Research Centre for the Humanities, Budapest, Hungary. All procedures were carried out while wearing protective clothing. Separate work areas were irradiated with UV-C light, and surfaces were regularly cleaned with DNA-ExitusPlus™ (AppliChem) and/or bleach.

The surfaces of bones were mechanically cleaned and subsequently irradiated with UV-C light, whereas tooth surfaces were treated only with UV-C irradiation. Bone powder was obtained by drilling petrous bones (23) and teeth (24). DNA was extracted from the powder following (25) using automated liquid-handling systems. Two teeth (SAR062, SAR063) were processed using a minimally destructive protocol (15) with overnight incubation.

DNA libraries were prepared using partial uracil–DNA glycosylase treatment (UDG-half) according to Rohland et al. (26), with minor modifications for automation on liquid-handling platforms. Unique dual internal adapter combinations were used for each library. Libraries were then amplified using TwistAmp Basic (TwistDX Ltd.) and purified with AMPure XP beads (Agilent). For shotgun sequencing, libraries were indexed with unique iP5 and iP7 indices following (27).

Library DNA concentrations were measured with a NanoDrop spectrophotometer (Thermo Scientific), and fragment size distributions were assessed using an Agilent 4200 TapeStation system.

Next-generation sequencing (NGS) was performed on an Illumina NovaSeq X Plus platform (Novogene Company Ltd., Cambridge, United Kingdom; Novogene GmbH, Munich, Germany in case of SAR061, SAR062 and SAR063). Following initial screening, libraries with insufficient endogenous human DNA content were subjected to target enrichment with Twist Bioscience (Twist Custom Panel (101042); Design name: AncientDNA_1.41M SNP; Twist Design ID: TE-94002772) using the Twist Bioscience protocol (28), with modifications based on Rohland et al. (29).

### Ancient DNA data process and quality controls

Short read alignment of the Illumina sequenced reads to the GRCH37.p13 Homo sapiens reference genome was done with PAPline (30) using the default settings. X chromosomal contamination was estimated with exactly the same methods and software versions as published in (31). The software Yleaf v2.2 was used to determine Y chromosomal haplogroups of the male samples.

### Imputation and phasing

The methods that were used for whole genome imputation and phasing are strictly identical to (31). All scripts that were used are available in the original GitHub repository of the paper referenced: https://github.com/ArchGenIn/AHP_Gerber2024/tree/main. For IBD analysis, only individuals with at least 280000 SNPs on the 1240k panel were considered. The GLIMPSE software package (32) was used on the select samples, using the v1.1.1 version of each precompiled, static executable. Ali Akbari (Harvard Medical School) shared the 1000 Genomes Project (30X from NYGC) on hg19/GRcH37 reference panel to be used. As for the input of the imputation pipeline, a standard workflow with bcftools mpileup and bcftools call v1.10.2 was used to compute the genotype likelihoods of the individuals at given sites.

Following imputation, the genotype probability was calculated. The genotype uncertainty for each SNP was represented by a three-element genotype probability/genotype posterior (GP) vector corresponding to the three possible diploid genotypes (00, 01 and 11). For each SNP, the maximum value among the three GP values, hereafter referred to as max(GP), was used as a measure of confidence in the assigned genotype. For the 33 relevant samples, max(GP) values were calculated for all 1,094,857 SNPs. To summarise imputation quality at the individual level, we calculated, separately for each sample, the proportion of SNPs with max(GP) > 0.99 on chromosome 3 (QC_ch3) and genome-wide (QC_gw), the genome-wide proportion of SNPs with max(GP) ≤ 0.5 (UC_gw), the genome-wide mean of 1 − max(GP), and the 5th, 10th and 25th percentiles of the genome-wide max(GP) distribution. Per-sample values and descriptive summaries across the 33 samples are provided in Table S12.

In addition, cohort-level summary metrics were calculated across the 33 samples and are provided in the same Table S12.

### IBD

IBD segments were called with ancIBD v0.8 through ancibd-pipeline. The run-specific ancIBD parameters are documented in the ancibd-pipeline repository (docs/parameterization_AF_ALL_2026.md). Samples were included in IBD calling if, after imputation, at least 70% of chromosome 3 1240k variants had maximum genotype probability greater than 0.99 (https://github.com/ArchGenIn/ancibd-pipeline).

All IBD results (n = 1,124 samples) were visualized using *Gephi* (v0.10.1) (33). IBD connections were restricted to segments exceeding 1×10 cM, due to the high number of false-positive hits observed for shorter segments as described by Gerber et al. (2024). The IBD-graph (Fig. 4) was built using the *MultiGravity ForceAtlas 2* layout algorithm (34).

### IBD network construction and module-level normalization

We constructed an individual-level identity-by-descent (IBD) sharing network using pairwise IBD segments. Edges representing IBD connections between individuals were obtained from a precomputed Gephi-compatible edge list. Each individual was assigned to a predefined genetic module based on a node metadata table. Individual-level edges were aggregated to the module level by replacing individual identifiers with their corresponding module labels. For each module pair, observed IBD connections were counted as the total number of edges between all individuals belonging to the respective modules. To account for differences in module size, we calculated the number of possible connections within and between modules. Within-module expectations were defined as *n(n−1)/2*, where n is the number of individuals in a module, while between-module expectations were defined as *n_i_ x n_j_*, where *n_i_* and *n_j_* are the sizes of the two modules.

The normalized IBD sharing was expressed as a ratio of observed to possible connections for each module pair, yielding a symmetric module-by-module matrix. This matrix was constructed by aggregating undirected edges (treating Source–Target and Target–Source pairs as equivalent) and symmetrizing the resulting counts. Finally, module labels were annotated with their corresponding sample sizes, and the resulting matrix was exported as a tabular file (35).

### Population genetic and statistical analyses

Genetic relatedness was estimated using READv2 (https://github.com/GuntherLab/READv2) and KIN (36) (for results, see Table S10). For PCA, ADMIXTURE analysis, and *f*-statistics, the dataset was merged with the AADR database v62 (37). PCA was performed using the smartpca software (38) on the 590k “HO” SNP panel (37), while *f*-statistics and ADMIXTURE analysis was carried out using the ADMIXTURE software (39) on the 1240k SNP panel (37). Outgroup *f_3_*-statistics of the form *f_3_*(Target, Test, Outgroup) were computed using qp3Pop from ADMIXTOOLS on the 1240k panel to measure shared genetic drift between populations Target and Test relative to the Mbuti outgroup. Following (40), higher *f_3_* values indicate greater shared genetic history between the tested populations.

For the ADMIXTURE analysis, a dataset containing genomic data from modern and ancient individuals representing European, Near Eastern and Asian populations was used and filtered by PLINK v1.9 (variants with more than 99% missing genotype data were removed). For the unsupervised ADMIXTURE analysis, only the samples with whole genome shotgun sequencing data (.SG, pseudohaploid calls) were used from the AADR v.62 database, and closely related individuals were excluded, as well. Supervised ADMIXTURE analysis was performed using six predefined source populations (see Table S3), similarly to the *f_3_* and qpAdm analyses. Related individuals were also excluded from the AADR v62 dataset; however, all investigated individuals were retained in the analysis.

Runs of homozygosity (ROH), which may indicate parental consanguinity and/or reduced population size, were identified using hapROH (19).

The qpAdm analyses were conducted in the ADMIXTOOLS v2 (41) R environment. For proximal ancestry modelling, qpAdm was applied with a right-group set composed of populations differentially related to the left-group populations (42) (i.e., the target and source populations) (See Table S6). The following six populations were included in the left-group set: a Central European source (Hungary_LaTene), a Northern European source (a pooled group including Estonia_IA, Latvia_BA, Lithuania_BA, Denmark_IA, Sweden_IA, Norway_IA, and Poland_Kowalewko_IA), an Iranian source (Iran_Hasanlu_IA), a Mongolian source (Mongolia_Slab Grave_EIA), as well as Pontic steppe sources (Ukraine_EIA_Scythian and Chernyakhiv) and Kazakhstan/Southern Ural steppe sources (Kazakhstan_Sarmatian and Russia_Sarmatian). Among multiple statistically significant models (α > 0.05), we consider the simplest models as most reliable, particularly those with higher p-values and lower standard errors (<0.08).

Ancestry proportions were estimated using fastmixture v1.3.0, a software for model-based ancestry estimation in unrelated individuals (43). The analysis was performed in unsupervised mode using the 2M_compatibility dataset (14) from AADR v66 (37). The number of ancestral components (K) was set to 7.

### Radiocarbon dating

In total, eight rib samples and three petrous bones were selected and analysed at the INTERCT laboratory of HUN-REN Atomic Energy Research Institute (ATOMKI) and Isotoptech Zrt., Debrecen, Hungary. Following an initial visual inspection and ethyl alcohol wash, the bones were crushed and ∼650 mg of all of them was used in an acid-base-acid (ABA) chemical pre-treatment, aiming to remove any potential organic and inorganic carbonaceous contaminants. Subsequently, the samples were gelatinised in pH3 solution overnight. Following this, the liquid mixture was filtered using a 2um grass fiber filter and the extracted gelatin was subjected to freeze-drying. Approximately, 3 mg of the obtained gelatin was combusted in an elemental analyzer, and the produced pure CO2 gas was reduced to graphite with an AGE device (EA-AGE). In the course of the measurement using a MICADAS type accelerator mass spectrometer, the 14C/12C isotope ratios of the sample were normalised to the international standard of oxalic acid II (NIST 4990C) (44,45). In addition to the actual sample, laboratory blank and standard bone samples were parallelly prepared and measured for the effective blank correction (46). The resulting conventional ^14^C ages were calibrated by OxCal, applying the IntCal2020 calibration curve (47,48).

### GIS-based map preparation

The maps presented in Figures 1 were created using QGIS (v3.40). Topographic relief was derived from the Copernicus WorldDEM-90 dataset, produced using Copernicus WorldDEM-90 © DLR e.V. 2010–2014 and © Airbus Defence and Space GmbH 2014–2018, provided under COPERNICUS by the European Union and the European Space Agency (ESA; all rights reserved). Hydrographic features were supplemented with data from Natural Earth (“Made with Natural Earth. Free vector and raster map data @ naturalearthdata.com.”). River and lake data were additionally supplemented using the HydroRIVERS and HydroLAKES datasets from HydroSHEDS (49,50).

## Ethics approval and consent to participate

Not applicable

## Consent for publication

Not applicable

## Availability of data and materials

The bam sequences have been uploaded to ENA (European Nucleotide Archive).

## Authors’ contributions

V.K, A.SZ-N and BM. designed the study. B.H. and J.K performed the laboratory and informatic processing. V.Cs., B.Sz. performed population genetic analyses and I.M. the radiocarbon analyses. V.K. summarized the archaeological evaluation, provided the historical background and interpretation. T.H., I.K. and I.J. performed the anthropological evaluation of the human remains. V.Cs., and A.SZ-N. wrote the paper. All authors read and discussed the manuscript.

## Acknowledgements

The authors would like to thank Benedek Érdi for his assistance with geoinformatics; Mónika Jászberényi (Ferenczy Museum Centre) for facilitating access to the archaeological material; and Boglárka Mészáros and András Tóth (Budapest History Museum, BTM) for their assistance in retrieving the osteological material from the Péceli Road cemetery (Budapest), László Szathmáry for the anthropological analyses.

The authors are also grateful to the following archaeologists for granting access to excavation materials: Klára Kővári (retired), Tibor Rácz (Ferenczy Museum Center), Róbert Patay (Ferenczy Museum Center), Zoltán Fekete (independent researcher), and Andrea Nagy (Rómer Flóris Museum of Art and History).

The authors would like to thank Viktória Oravecz for sampling, Viktória Bódis for performing the laboratory work, and Benjamin Áron Mikulecz for bioinformatic analyses, as well as Dániel Antoni for his help preparing Figure 1.

## Abbreviations

ANF: Anatolia Farmers
Baikal_N: Neolithic population from Baikal region
Balt_BA-IA: Bronze Age and Iron Age populations from Balticum
BCE: Before common era
c.: century
CB-GHP: Great Hungarian Plain in the Carpathian Basin
CE: Common era
cM: centimorgan
E-Asia_N_YR: Neolithic population of the Yellow River region from East Asia
East Siberian_HG: Hunter-gatherers from the East Siberia
EEF: Early European Farmers
EHG: Eastern hunter-gatherers
EU_N: European Neolithic
HG: Hunter-gatherer
Hung_LaTene: Iron Age La Tene culture of present day HungaryIA - Iron Age
IBD: Identity-by-descent
Iran_IA: Iron Age population from present day Iran (Iran_Hasanlu)
Iran_N: Neolithic population from Iran (Iran_GanjDareh)
ITA_Sic_IA: Iron Age population from present day Sicily, Italy
Mong_SlabG: Slab Grave culture in Mongolia
N: Neolithic
NW Eu_BA-IA: Bronze Age and Iron Age populations from Northwestern Europe
SNP: Single nucleotide polymorphism
PCA: Principal component analysis
ROH: Runs of homozygosity
Steppe_EBA: Early Bronze Age populations from the Russian Steppe
Steppe_Sarm: Sarmatian from the Kazakh and South-Ural Steppe
WHG: Western hunter-gatherers

