## Supplementary Information for "Microregional Genetic Networks and Continuity of Sarmatian Communities at the Western Edge of Barbaricum"

### 1. Archaeological context of the investigated Sarmatian and Hunnic-periods and sites

(by V. Kulcsár)

The archaeological material examined in this article was uncovered during excavations carried out in the first half of the 2000s, prior to the construction of the M0 motorway bypassing Budapest. Essentially, these consist of two Sarmatian-period cemeteries situated close to one another.

At the Üllő Site 5, groups of graves from a 3rd–4th-century potters’ settlement were uncovered. In areas practically untouched by the village’s structures, three such grave groups were situated, in some cases several hundred meters apart, each containing 28, 38 and 64 burials respectively. (Further excavations were carried out in the area in subsequent years, uncovering additional grave groups; however, these were not included in the current study.)

Ecser Site 7: A settlement of similar age, complete with its associated cemetery (134 graves), was excavated approximately 3 km from the Sarmatian village at Üllő. Here, the nature of the cemetery was different; grave clusters were less evident, and the layout was more scattered. In contrast to the Üllő cemetery, there were some superpositions between the settlement features (e.g. storage pits, drainage ditches, etc.) and graves, suggesting that in some instances the burials were dug into earlier, disused pits, whilst in others the village features cut through the graves. A characteristic feature of both the Üllő and Ecser cemeteries is that some of the graves were marked; there may originally have been burial mounds above them, a conclusion drawn from the fact that these burials were surrounded by ditches. Another common feature (which is, incidentally, generally common in Sarmatian cemeteries, not just at these sites) is that some of the dead were not buried according to customary traditions (typically with the head facing south, in a rectangular pit, with items of clothing, food offerings, tools, and weapons), but were instead thrown into a partially filled rubbish pit, or the bodies were placed on the floor of a house; furthermore – particularly at Ecser – it was a regular occurrence (mainly with children, but occasionally with adults too) that they were buried in the ditches surrounding the graves.

At the Üllő, Site 5 site and the adjacent Üllő, Site 9, several graves dating from after the Sarmatian cemetery and culturally distinct from it have been discovered (five or six and 4 respectively). These differ in their burial rites (for example, they were oriented northwards rather than southwards), and the types of artefacts found in them also differ from those of the Sarmatians. The finds recovered from them (so-called nomadic mirrors, bird-headed buckles, chip-carved brooches) clearly date them to the Hunnic period, at the latest to the mid-5th century. In most cases, these graves were dug into structures (pits, houses) within the Sarmatian settlement that were either partially or not yet filled in. The Hun-period burials are extremely scattered, sometimes located hundreds of metres apart. It is conceivable that the inhabitants had not yet left the Sarmatian village when these burials took place, but had only moved away from the part of the settlement where the Hun-period graves were dug into the structures that had not yet been filled in. In this regard, it should be noted that it is unclear how long the settlements at Üllő and Ecser existed, and certain types of objects found in the graves also suggest that Sarmatians were still living and being buried here at the beginning of the 5th century.

Not far from the Üllő and Ecser sites, near Ecser, Site 7, further Hun-period graves have been discovered: three at the Ecser 6 site and two at the Maglód 1 site. Genetic analysis may provide an answer to the question of whether they were related to the people buried in the Hun-period graves at the Üllő Sites 5 and 9, and whether we can speak of a similar origin in their case.

### Description of the investigated burials

#### Ecser 7 site

Settlement features mentioned in the text all belong to the Sarmatian site, dating to the 3rd-4th centuries.

##### Feature 147 (SAR006)

A girl’s undisturbed burial dug into enclosure 34, orientation: SSE-NNW, L.: 115 cm, w.: 50 cm, d.: 48 cm. Rectangular pit grave. It is not clear whether it was dug into the enclosure before or after it was filled. The skeleton was in a regular position; the bones were well preserved. Skeleton’s length: 95 cm. Genetic sex: female.

Finds: earrings, necklace of glass beads, carnelian and glass bead bracelets.

##### Feature 151 (SAR007)

Almost undisturbed grave of an adult woman, orientation NEE-SWW, d.: 2 cm.

The burial was partly dug into enclosure 157. Well preserved bones, length of the skeleton: 160 cm. Genetic sex: male. No finds.

##### Feature 222 (SAR008)

Looted burial of an adult woman surrounded with enclosure 294. Orientation: SE-NW. L.: 280 cm, w.: 105 cm, d.: 40 cm.

Rectangular grave pit. Only the skull and arms were in situ; traces of a coffin (L. 250 cm, w.: 80 cm). The bottom of the pit was regularly lined with stones at the head and feet. Genetic sex: female.

Finds: glass and carnelian beads, bronze pin.

The enclosure 294 was 980 cm in diameter, its entrance’s w.: 110 cm. Finds: fragments of a hand formed pot, animal bones, stones. A child’s grave (no. 1347) was dug into the ditch.

##### Feature 480 (SAR010)

Burial of a girl, orientation SE-NW. L.: 110 cm, w.: 45-50 cm, d.: 35 cm.

Rectangular pit dug into the bottom of enclosure 34. Slightly disturbed; both hands of the pelvis. Length of the skeleton: 80 cm. 3-6 years old girl, genetic sex: female.
Finds: bronze bracelets, torc, brooch, axe-pendant.

**Feature 481 (SAR011)**

Burial of an adult, orientation SE-NW. L.: 247 cm, w.: 104 cm, d.: 16 cm.
Rectangular pit grave, undisturbed grave of a woman, genetic sex: woman. Length of the skeleton: 170 cm.
Finds: a silver and a bronze brooch, a silver and a bronze earring, glass beads, bronze belt ring, spindle whorl, many glass bead and carnelian beads that embroidered the hem, handmade pot.

**Feature 493 (SAR012)**

Child’s grave, dug into the bottom of enclosure 1335. Orientation SSE-NNW. L.: 120 cm, w.: 85 cm, d.: 29-34 cm.
Almost oval grave pit with a fragment of millstone in the northern part and one under the skell. Age: around 3 years. Genetic sex: male.
Finds: one silver and two bronze bracelets, one glass bead, bronze brooch, bronze torc, small wheelmade bowl.

**Feature 520 (SAR022)**

Adult buried in an irregularly shaped settlement feature: a round, beehive-shaped pit. Orientation N-S, diam.: 100 cm, d.: 76 cm. The skeleton laid on a fill layer, 10-14 cm above the bottom of the pits. Right arm bent, hand on the pelvis, left arm stretched, the bones of the hand were missing. Bent knees splayed outwards. No finds.

**Feature 1353 (SAR014)**

Adult burial dug into a settlement feature: a round pit situated inside enclosure 138. Orientation W-E. L.: 110 cm, w.: 65 cm, d.: 48-53 cm.
Rectangular grave pit, a skeleton in a strongly contracted positing, lying on the right side. Right arm stretched under the body. Adult woman, genetic sex: female.
Finds: silver lunula.

**Feature 1436 (SAR015)**

Undisturbed burial of an adult. Orientation S-N. L.: 250 cm, w.: 110 cm, d.: 70 cm.
Grave of an old woman buried in a coffin. Genetic sex: female.
Finds: bronze disc brooch with calcedony inlay and a bronze crossbow brooch, pierced denarius of Hadian, necklace of chalk, carnelian, coral and glass beads, pair of bronze bracelets, spindle whorls, bronze pin, bronze belt ring, carnelian, chalk and glass beads decorating the belt, chalk, glass and carnelian beads of bracelet decorating both wrists, silver

bracelet, chalk, glass, carnelian beads decorating the trousers or boots, terra sigillata cup, bronze earring, fragment of a finger ring(?), 3 silver rings possibly belonging to the necklace, disc brooch with amber inlay, bronze buckle.

##### Feature 1900. objectum (SAR017)

Hardly preserved child’s burial. Orientation SE-NW. L.: 190 cm, w.: 75 cm, d.: 40 cm.

Rectangular grave pit. Only the skull preserved. Genetic sex: male.

Finds: iron buckle, five bronze (belt?) fittings, bronze buckle, iron knife, 16 bronze fittings (probably details of a whip), iron brooch, wheelmade vessel, iron carabiner (detail of horse harness?).

##### Feature 2000 (SAR019)

Looted grave of an adult woman(?). Orientation SE-NW. L.: 250 cm, w.: 125 cm, d.: 30 cm.

Rectangular grave pit cut by a later settlement feature and enclosure 1574. Probably looted already before the superpositions. Skull on the original place, leg bones thrown in the NW end of the grave. Genetic sex: female.

Finds: small Roman bowl, bronze bracelet, glass, amber and carnelian beads.

##### Feature 2200 (SAR020)

Child’s disturbed burial. Orientation SE-NW.

The grave was dug into an earlier settlement pit and later cut and partly demolished by a settlement ditch. Only the skull remained intact. Genetic sex: male.

Finds: two glass beads, bronze bracelet.

##### Feature 2426 (SAR034)

Looted grave with coffin surrounded by enclosure 2425. Orientation SE-NW. L.: 290 cm, w.: 140 cm, d.: 125 cm.

Only some long bones and pieces of skull remained. Anthropological sex: male, age: 50-65. Genetic sex: male.

Finds: iron dagger, buckle, iron shield boss, iron brooch, iron spearhead, iron buckles, fragment of glass vessel.

##### Feature 2234 (SAR023)

Burial in a settlement feature, round, beehive-shaped pit: two human skeletons lying on each other separated by a 15 cm thick layer of fill. Diameter of the pit: 120 cm.

Lower skeleton: E-W, some cm above the bottom of the pit, lying on back with its head turned to the right, arms outstretched and bent at the elbows, legs splayed out at a sharp angle to the left relative to the body. Well-preserved bones. Anthropological sex: male, age: 22-35. Genetic sex: female.

Upper skeleton: SSE-NNW, in contracted position on its left side. Well-preserved bones. Anthropological sex: male.

Finds: one glass bead, bronze strap, bent iron strap.

**Feature 2465 (SAR035)**

Female burial in coffin. Orientation S-N. L.: 260 cm, w.: 120 cm.

Rectangular grave pit cutting an earlier settlement feature. Slightly disturbed by animal burrows. Length of the skeleton: 160 cm. Genetic sex: woman.

Finds: spindle whorl, iron and bronze brooch, denar of Crispina, bronze buckle, glass beads of the necklace.

**Feature 3059 (SAR036)**

Male burial in a coffin. Orientation SE-NW. L.: 192 cm, w.: 88 cm.

Rectangular grave pit covering an earlier settlement feature. The skeleton was robust, its preservation was unusually good. Length of the skeleton: 170 cm. Anthropological sex: male, age: 35–45. Genetic age: male. No finds.

**Feature 3418 (SAR025)**

Looted burial of a woman. Orientation SE-NW. L.: 353 cm, w.: 160 cm, d.: 60 cm.

Rectangular grave pit, coffin possibly inside a wooden construction. Only the skull was on its original place. The burial was situated surrounded by enclosure 360, together with male grave 2997.

Finds: spindle whorl, bronze ring, chalk, glass, carnelian, coral beads.

**Feature 3552 (SAR027)**

Burial of an adult in contracted position, in a coffin(?). Orientation ENE-WSW L.: 200 cm, w.: 50-60 cm, d.: 20 cm.

The grave pit was deepened into a settlement ditch. The skeleton laid on its left side, its right arm under the body, the left slightly bent. The preservation of the bones is similar to the Sarmatian ones. Anthropological sex: female, age: 35-50, ad-mat. Genetic sex: female. No finds.

**Feature 4624 (SAR021)**

Burial of a woman in strongly contracted position in a settlement feature: round, beehive-shaped pit. The skeleton laid on a thin fill layer. Orientation NW-SE. Diameter of the pit 160 cm, d.: 160 cm. The left arm was lifted to the left shoulder, bending the right arm against the chest, and leaning both legs to the right. Anthropological sex: female, age: 23-27. Genetic sex: female.

Finds: one iron and two bronze bracelets, glass beads decorating the hem, spindle whorl

##### Feature 5519/1-4 (SAR028, SAR029, SAR030, SAR031)

“Family” burial with four skeletons. Orientation SE-NW.

The grave was dug into a settlement pit and ditch.

Skeleton 1 (child) laid at the right leg of skeleton 2. Bone preservation was bad, the skeleton preserved only partly. Anthropological age: 2-4. Genetic sex: male. No finds.

Skeleton 2 belonged to a man; the bones were well preserved. Anthropological sex: male(?), age: 35-55, ad-mat.

Skeleton 3’s right arm was on the chest of skeleton 2. Well-preserved. Anthropological sex: female, age: 20-23, juv.

Find: iron knife, iron object.

Skeleton 4 was at some distance from others. Well-preserved bones, robust build. Anthropological sex: male, age: 35-45, ad–mat. Genetic sex: male.

Finds: iron buckle, iron knife, iron clamp.

##### Feature 6824 (SAR032)

Body thrown into a settlement feature (beehive-shaped pit). Orientation W-E. Diameter: 160 cm, d.: 115 cm.

The skeleton in contracted position lied on the lower part of the fill, on its right side. Part of it was destroyed by the next pit. Genetic sex: male.

##### Feature 7096 (SAR033)

Double burial. Orientation S-N. L.: 250 cm, w.: 65 cm, d.: 96 cm.

The grave was probably superimposed by a settlement feature (house).

One of the skeletons partly laid on the other, it seems that two of them were buried at one time.

Skeleton 1 (upper) had its left hand across the body. It was undisturbed. Anthropological sex: female, age: 35-50, ad-mat, genetic sex: female.

Find: wheelmade vessel.

Skeleton 2 (lower) was not disturbed by the upper one. They overlapped by two-thirds; skeleton 2 was located on the central axis of the grave, while the first lay to the left of the central axis. Anthropological sex: male, age: 16–18 juv.

No finds.

#### Üllő Site 5

##### Feature 782 (SAR037)

Burial of a man. Orientation S-N. L.: 252 cm, w.: 160 cm, d.: 25-38 cm. Large rectangular grave pit with ledges. Well-preserved bones, the length of the skeleton: 169 cm. Anthropological gender: male, age: 23-40. Genetic gender: male.

Finds: wheelmade vessel, denarius of Marcus Aurelius, small iron buckle, iron brooch, iron knife

**Feature 959 (SAR038)**

Male buried into a settlement feature: round, beehive-shaped pit. Orientation ESE-WNW. Diameter of the pit: 190 cm, d.: 85 cm. The pit covers enclosure 601 (without grave).

The skeleton laid on its right side, in the NNE part of the pit on a 30 cm thick fill layer. Its knees were bent, the right hand was at the jaw, left hand in front of the chest. Length of the skeleton: 180 cm. Anthropological gender: male, age: 40-80. Genetic gender: male.

No finds.

**Feature 999 (Hunnic period) (SAR039)**

Disturbed burial of a woman. Orientation. NE-SW. L.: 224 cm, w.: 58 cm, d.: 39-53 cm. The grave pit and it 991/I covered each other, it is not clear which one was in superposition.

Rectangular grave pit. The right arm was broken, the ulna and radius was missing. The skull and the mandible lying separately near it were disturbed. Medium preserved bones. Length of the skeleton: 160 cm. Anthropological gender: female, age: 23-40.

Finds: so-called nomadic mirror, wheelmade jug, whetstone, necklace of glass and bronze beads, iron knife, animal bone, bronze object.

**Feature 2425 (SAR041)**

Undisturbed(?) burial of an adult. Orientation SE-NW. L.: 235 cm, w.: 70–142 cm, d.: 26 cm. Irregular, rhomboid grave pit. The right forearm was missing. Well-preserved bones. Length of the skeleton: 178 cm. Anthropological gender: male, age: 30-60.

Finds: iron brooch, small wheelmade gritty pot.

**Feature 4867 (SAR042)**

Undisturbed burial of an adult. Orientation SE-NW. L.: 236 cm, w.: 80 cm, d.: 35 cm.

Rectangular, slightly asymmetric grave pit. The grave cuts the exterior edge of feature (enclosure) 4865, and a settlement feature.

Regular situation of the dead, well preserved bones. Length of the skeleton: 170 cm. Anthropological gender: male, age: 26-35.

Finds: iron buckle, iron brooch, wheelmade little jug.

**Feature 4881 (SAR043)**

Undisturbed burial of a youngster. Orientation SE-NW. L.: 190 cm, w.: 80 cm, d.: 22 cm.

Right arm bent onto the pelvis, left arm bent, hand on the right arm. There was a hole on the skull – trepanation? Well preserved bones. Length of the skeleton: 148 cm. Anthropological gender: ?, age: 12–15 (according to László Szathmáry) or 15–20 (according to István János).

Finds: iron brooch(?) or clamp, iron wire, wheelmade bowl, two white pebbles.

**Feature 4887 (SAR044)**

Female burial. Orientation S-N. L.: 120 cm, w.: 70 cm, d.: 12 cm.

An irregularly shaped rectangular grave pit dug into enclosure 4843. The enclosure probably was filled after the burial. Position of the dead was irregular: lying on its back with the legs drawn up high and the lap “open to the sky.” The arms were bent at the elbows, with both hands covering the eyes and face. The skull had been trepanated. Well preserved bones. Length of the skeleton: 83 cm. Anthropological gender: female, age: 23-40.

Finds: a small pebble, glass and amber beads. It is not clear whether it was a Sarmatian or Hunnic-period grave.

**Feature 4889 (SAR045)**

Disturbed grave of a dead buried into the topsoil. SE-NW. D.: 10 cm.

Regular position. The upper body was looted, right thighbone and legbone was missing. Length of the skeleton: 173 cm. Anthropological gender: male, age: 60-69.

Finds: iron buckle, wheelmade bowl imitating terra sigillata (Drag. 33).

**Feature 4902 (SAR062)**

Disturbed burial in coffin, surrounded by enclosure 4901. Orientation SE-NW. L.: 366 cm, w.: 236 cm, d.: 32 cm.

The bones were scattered without system. Anthropological gender: female, age: 30-60.

Finds: bronze buckle, bronze ring, spindle whorl, amber, glass, coral beads.

**Feature 4913 (SAR046)**

Undisturbed burial of an adult. SSE-NNW. L.: 245 cm, w.: 115 cm, d.: 18 cm.

Stretched position, well-preserved bones, hand and feet bones were missing. Length of the skeleton: 170 cm. Anthropological gender: male, age: 23-40. There was a stone under the skull.

Finds: bronze buckle, belt end and fittings of a belt which was unfastened and placed in the grave so that it did not encircle the waist directly but was wrapped around the body outside the ribcage; iron knife, iron brooch, wheel made vessel.

**Feature 5909 (SAR049)**

Disturbed burial of adult in coffin placed on a wooden construction; surrounded by enclosure 5987. Orientation SE-NW. L.: 263 cm, w.: 87 cm, d.: 85 cm.

Slightly irregular grave pit. Looting effected the upper body. Anthropological gender: male, age: 50-70.

Finds: bronze bracelet, Scythian bronze arrowhead, fragment of a buckle, coral, amber, carnelian, glass beads, Roman bronze coin of Claudius II.

#### Feature 5972 (SAR050)

Disturbed burial of an adult in coffin. Orientation SE-NW. L.: 260 cm, w.: 105 cm, d.: 18 cm. Part of the skeleton was in situ. Length of the skeleton: 160 cm. Anthropological gender: male, age: 50-80.

Finds: fragments of a wheel made vessel, iron knife, 3 pieces of antler.

#### Feature 5976 (SAR051)

Skeleton “A”.

Undisturbed burial of an adult in coffin, on the eastern part of the grave pit where another – looted – dead was found. Orientation SE-NW. L.: 220 cm, w.: 160 cm, d.: 55 cm. The grave was surrounded by enclosure 5975.

Poor preservation of the bones. Both hands partly under the pelvis. The knees slightly bent. Length of the skeleton: 172 cm. Anthropological gender: 172 cm, age: 30-60 cm.

Finds: iron brooch, silver buckle, iron knife, iron plate, stone knapping, bronze ring.

#### Feature 5983 (SAR052)

Disturbed grave of an adult buried in a coffin. Orientation SE-NW. L.: 220 cm, w.: 93 cm, d.: 54 cm

Rectangular grave pit. The right hand of the skeleton was on the pelvis. The skull and breast bones were disturbed. Anthropological gender: female, age: 55-63. Legnth of the skeleton: 170 cm.

Finds: two bronze bracelets, iron wire, carnelian, amber, glass beads, bronze and silver disc-brooch with amber inlay, 2 bronze pins, wheel-made bow, bronze coin of Gallienus/Claudius Gothicus/Quintillus, spindle whorl.

#### Feature 7501 (SAR054)

Disturbed burial of an adult in coffin, surrounded by enclosure 7099. Orientation SE-NW. L.: 260 cm, w.: 100 cm, d.: 72 cm.

Breast bones, right hand and skull were disturbed. Both hands were under the thigh bones. Good preservation of the bones. Anthropological gender: male, age: 40-80. Length of the skeleton: 182 cm.

Finds: iron dagger, wheel made bowl, iron brooch(?).

#### Feature 7503 (SAR055)

Disturbed burial of an adult in a coffin. Orientation SE-NW. L.: 282 cm, w.: 83 cm, d.: 72 cm. Rectangular, elongated grave pit. During the looting, the skull, right and left arm, left pelvis were disturbed. Length of the skeleton: 167 cm. Anthropological gender: female, age: 23-40.

Finds: glass, coral and amber beads, bronze bracelet(?), spindle whorl, wheel made mug.

#### Feature 7520 (SAR061)

Badly disturbed burial of an adult in coffin. Orientation SE-NW. L.: 255 cm, w.: 83 cm, d.: 20 cm.

Only the right arm, pelvis and thigh bone remained in situ. Anthropological gender: female, age: 30-60.

Finds: glass, amber, carnelian beads, spindle whorl, wheel made bowl, iron kinfe.

##### Feature 7723 (Hunnic period) (SAR057)

Partly disturbed burial of an adult in coffin. NNE-SSW. L.: 280 cm, w.: 120 cm, d.: 98 cm.

Irregular, elongated grave pit. Length of the skeleton: 162 cm. Anthropological gender: female, age: 50-59.

Finds: wheel made gritty jug, goat skull, 2 pig mandible fragments, bronze brooch, iron broch, encrusted glass beads.

##### Feature 7735 (Hunnic period) (SAR058)

Undisturbed child burial in a coffin, superposing Sarmatian settlement pits. Orientation NNW-SSE. L.: 150 cm, w.: 47 cm, d.: 23 cm.

Poorly preserved bones. Length of the skeleton: 85 cm. Anthropological gender: ?, age: 5.

Finds: iron torque, bronze crescent-shaped hairring, silver kidney-shaped buckle, iron knife, egg, almost complete chicken skeleton, wheel made jug, gritty wheel made mug.

#### Üllő Site 9

##### Feature 191 (Hunnic period) (SAR059)

Undisturbed burial of an adult cut into the floor of a semisubterranean dwelling from the Sarmatian Age ($4^{th}$ century AD) settlement. At the time of the burial the house had not been filled yet, but probably already had not been in use. Orientation ESE-WNW. L.: 223 cm, w.: 90 cm, d.: 22-32 cm.

Regular grave pit. The left hand of the dead was under the pelvis. The right leg was broken. Good preservation of the bones. Anthropological gender: male, age: 50–70. (According to the observations made on the spot: young woman).

No finds.

Although the grave contained no grave goods, its dating to the Hunnic period is based on the fact that – like grave 839 (see below), located relatively nearby at 197 m – it was dug into the floor of an unfilled Sarmatian house. The unusually good condition of the skeleton also argues against it belonging to the Sarmatian Age.

##### Feature 793 (Hunnic period) (SAR060) (1)

Regular burial of a man, cut into the fill of a Sarmatian waste pit. Orientation N-S. L.: 230 cm, w.: 70 cm, d.: 150 cm.

Rectangular grave pit. Skull turned to the right, hands lying on the thighs. The deceased may have been lying on a spread-out horsehide, as suggested by the following circumstances: the horse skull was located to the right of the human skull, to the northwest, and the animal’s two front legs (uncut) were partially beneath the human skeleton. The two hind legs were found outside the human legs, running parallel to them. Between the two human legs, we uncovered the horse’s tail bones. Length of the skeleton: 155 cm. Anthropological gender: male, age: 30-60.

Finds: wheelmade jug, sheep’s sacrum and its 8 contiguous caudal vertebrae, big and small iron buckle, bit and three bronze buckles probably belonging to horse harness, iron knife, flint.

##### **Feature 839 (Hunnic period) (SAR063)** (2)

Disturbed burial cut into the floor of an unfilled semisubterranean dwelling of the Sarmatian settlement. Orientation N-S. L.: 230 cm, w.: 110 cm, d.: 115 cm.

Rectangular grave pit. The skull and the lower part of the skeleton was disturbed. Probably traces of a coffin. Anthropological gender: female, age 66-75.

Finds:

Bird-headed bronze buckle, iron knife, pair of gilded silver chip-carved bow brooches, 4 glass beads.

#### Ecser, Site 6

##### Feature 1527 (SAR003)

Burial of child. Orientation: N-S.

Rectangular grave pit. Age: ca. 8. Genetic gender: male.

Finds: piece of stone, handmade vessel, fragments of shells, bronze ring, buckle(?).

##### Feature 2465 (SAR004)

Looted burial of a woman. Orientation: NNW-SSE. L.: 220 cm, w.: 75 cm, d.: 39-42 cm.

Well-preserved bones, right hand on the pelvis, left hand along the body. Length of the skeleton: 80 cm. Anthropological gender: female, age: 35-40. Genetic gender: male.

Finds: pair of golden openwork polyhedric earrings decorated with red glass insets, bronze belt(?) ring, whetstone, iron knife, fragments of bronze and iron objects.

##### Feature 2492 (SAR005)

Burial of a child. Orientation: N-S. L.: 138 cm, w.: 50 cm, d.: 10 cm.

Medium preservation, part of bones missing. Length of the skeleton: 115 cm. Anthropological age: 5-6. Genetic gender: female.

Finds: fragmented handmade vessel, 7 glass beads.

#### Maglód, Site 1

##### Feature 1068 (SAR001)

Burial of a woman in a coffin. Orientation: NNW-SSE. L.: 242 cm, w.: 73 cm, d.: 142 cm. Looted in the process of the archaeological excavation.

Regular position, deformed skull. Anthropological age: 16-18, genetic gender: female.

Finds: Léva/Levice type bronze brooch, bronze polyhedric earring, glass and amber beads, glass beads probably decorating a purse, iron arrowhead, pair of silver bracelets, 2 bronze bracelets, bronze fingering, a bigger and a smaller silver buckle, pair of silver shoe buckles, iron knife, 2 bronze tinklers, eggshell, bird bones, wheel made jug.

#### 2. Pedigrees within the cemeteries

Several biological relatedness was identified both among the analyzed individuals and between them and previously published Sarmatian individuals (3). First- and second-degree relationships were detected within individual sites (see Table S10), whereas no such close relationships were observed between sites. The most notable cases involve two families.

One family, of East Asian origin, was identified at the 5th-century Ecser 6 site, where the only analyzed individuals from this site were recovered from different graves. The mother (SAR004), a 30–40-year-old female, was buried with her children: a 6–8-year-old daughter (SAR005) and a 3–4-year-old son (SAR003). Their mitochondrial haplogroup (D4j11) indicates an East Eurasian origin, as does the son’s Y-chromosomal haplogroup (N1a1a1a1a4, N-M2115), which is also common among populations of Northeast Asia. These data support an Asian origin for the entire family. However, compared to the dominant Inner Asian ancestry component of the mother (SAR004), the offsprings show an increased proportion of the Iranian Iron Age and Steppe Sarmatians components (see Fig. 2c and Table S3), suggesting a steppe-derived paternal lineage.

The second family was uncovered from mass grave 5519 at the Ecser 7 site (beginning of the 5th c. CE - based on radiocarbon dating). The parents (SAR030, a 20–23-year-old female; SAR029, a 35–50-year-old male) and their son (SAR028, aged 2.5–4 years) display a European genetic profile, most similar to local Iron Age populations. The same mass grave also contained another individual, a 35–45-year-old male (SAR031), who was not related to this nuclear family but showed second-degree relatedness with two other individuals: SAR006 (grave 147, a 4-year-old girl) and SAR033 (grave 7096, a 35–50-year-old female), whose burial was located at a considerable distance from both the cemetery and the mass grave. SAR031 and SAR033 were maternally related, as indicated by their shared mitochondrial haplogroup (H105).

Additional second-degree relationships were identified at the Ecser 7 site:

- SAR006 (grave 147, a 4-year-old girl) and SAR010 (grave 480, a 3–4-year-old girl) were buried next to each other within a circular ditch grave structure. Their similar mitochondrial haplogroups (T2 and T2b) indicate a maternal relationship, most likely as cousins.
- SAR014 (pit grave 1353, a 61–70-year-old female) shows a second-degree relationship with SAR011 (grave 481, a 65–70-year-old female), though not on the maternal line, as their mitochondrial haplogroups differ (W5a vs. H5a3a). However, SAR014 shares a maternal second-degree relationship with SAR019 (grave 2000, a 23–40-year-old female), as both belong to haplogroup W5a.
- SAR012 (grave 493, a 1–2-year-old boy buried in a ditch/enclosure) and SAR025 (grave 3418, a 35–40-year-old female buried within a ditch-enclosed grave) also show a second-degree relationship. Given their different haplogroups (T2a1a and U3b) and

spatial proximity, a paternal-line relationship such as grandparent–grandchild or cousins is likely.

- SAR017 (grave 1900, a 6–9-year-old boy) and SAR034 (grave 2426, a 50–65-year-old male) show a paternal second-degree relationship, supported by their shared Y-haplogroup (I2a1a2a). SAR034 was buried at the center of a ditch-marked grave, while SAR017 was interred in an unmarked grave at some distance.

At the Üllő 5 cemetery, two biological relationships were identified:

- A first-degree parent–child relationship (father–son) between Sarmatians SAR041 (grave 2425, a 30–60-year-old male) and SAR046 (grave 4913, a 23–40-year-old male), who were buried relatively far apart, the SAR041 was buried far from the cemetery in an irregular rhomboid pit grave.
- A second-degree relationship between two closely located but otherwise isolated Hunnic period graves: SAR057 (grave 7723, a 50–59-year-old female) and SAR058 (grave 7735, a 5-year-old boy).

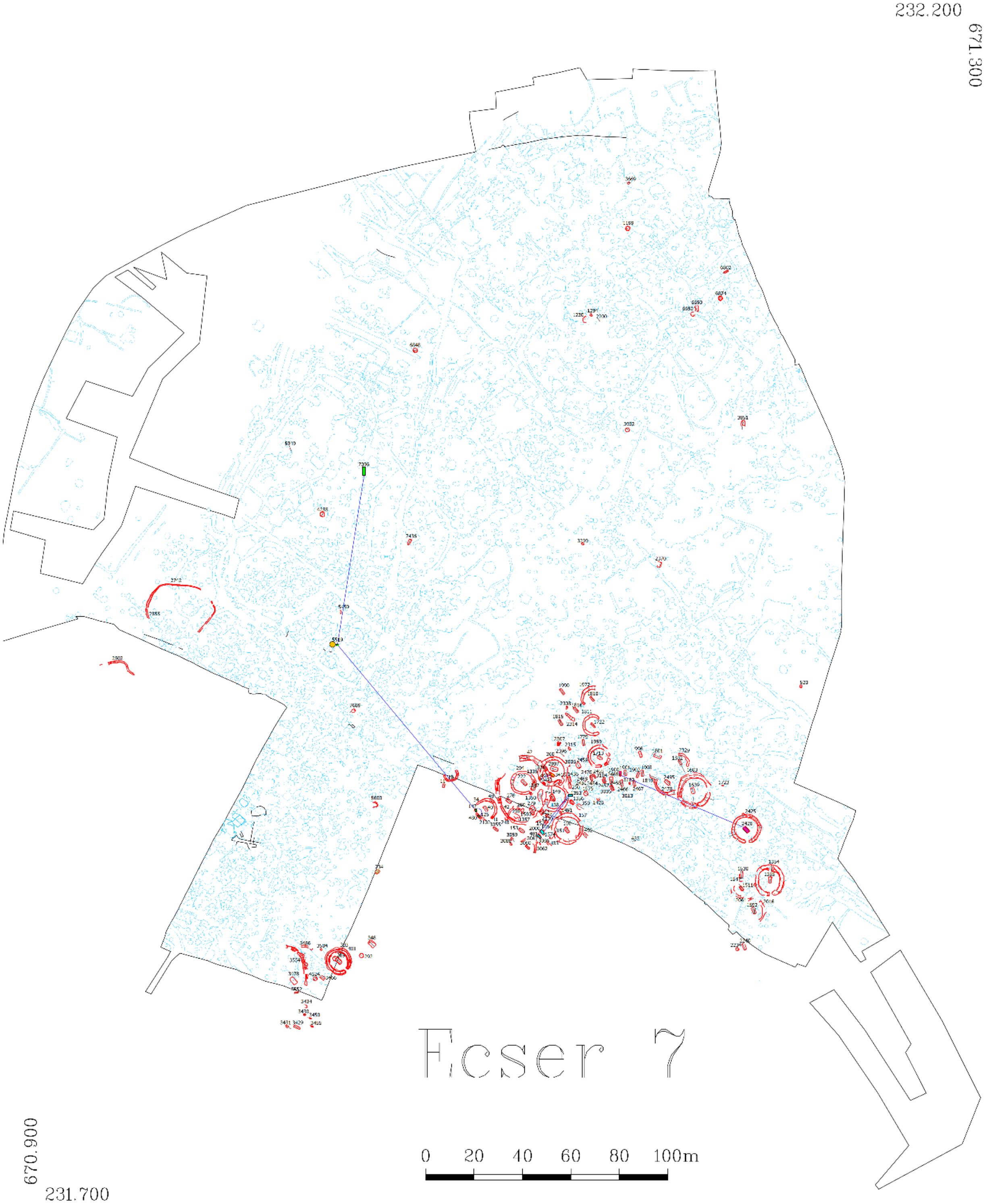

232.200
671.300
3669
1199
6802
6874
6650
6652
1230
1294
2200
6848
3932
3851
5919
7396
4255
7436
3239
2370
2742
2855
5459
5519
2502
7689
520
1990
1972
1810
2308
1816
1811
1815
2314
1722
2307
1775
2315
1959
2396
1713
996
1801
2329
1932
42
360
2997
3006
2459
294
1335
222
2470
1900
1901
1902
1903
1436
2469
2465
11
2457
3005
2466
2467
3182
3013
1849
2495
2478
1603
1639
1723
149
1353
1356
1675
350
1426
276
1350
279
34
48
147
40
125
480
2102
41
3055
248
42
195
1580
1357
138
1491
157
153
152
2000
481
1574
151
150
3059
3088
3060
3062
483
435
2425
2426
1354
1355
1530
1547
1511
2061
2016
1592
2240
2234
5600
234
348
303
401
292
269
3486
3504
3554
3478
4624
3466
3552
3434
3430
3450
3431
3429
3455
Ecser 7
0 20 40 60 80 100m
670.900
231.700

a)

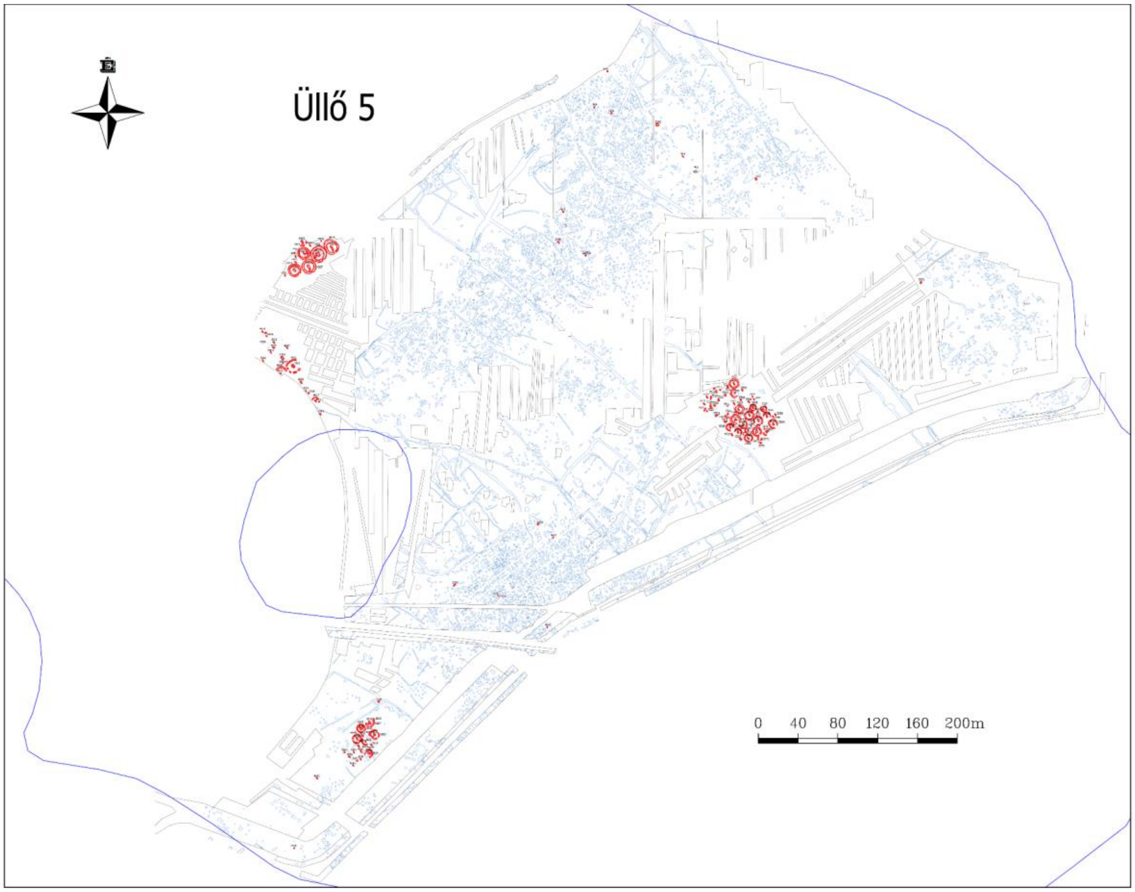

b)

*Figure S1. The map with graves and features in red at Ecser 7 sites, biological relatedness is indicated by blue lines between the graves (a). The map of the Üllő 5 site (b).*

### 3. Detailed population genetic assessment of the 5th-century sites

At the Üllő 5 site, in addition to the 3rd–4th century Sarmatian type burials, six graves - dated to the 5th century Hunnic period - were also uncovered, five of which were included in this study. Two individuals (SAR039, grave 999; SAR058, grave 7735) show an eastward shift in PCA, two (SAR044, grave 4887; SAR057, grave 7723) fall within the European genetic range of the 3rd–4th century Sarmatians, and one (SAR038, grave 959) displays Northern European affinity.

These patterns are also reflected in the modeling of genetic components. In both supervised and unsupervised ADMIXTURE analyses, East and Inner Asian components are strongly represented in the two “eastern” individuals, while these are minimal (SAR044) or absent (SAR057) in the others. The SAR038 sample exhibits a genetic profile consistent with its PCA position: its Northern European origin is supported by the absence of East/Inner Asian and Iranian components, and by the dominance (73%) of a component maximized not only in Steppe_Yamnaya populations but also in Northwestern European Bronze and Iron Age groups. In supervised ADMIXTURE, Inner Asian and Iranian components are likewise absent, the southern (ITA_Sic_IA) component is minimal, while the Baltic component is slightly elevated compared to other Sarmatian individuals.

According to $f_3$ statistics (Z-score > 60), SAR039 shows somewhat greater affinity to Inner Asian and Kazakh Iron Age Saka populations than to other steppe, Iranian, or European Iron Age groups (Table S4). qpAdm modeling suggests two main acceptable proxy sources: Mongolian Slab Grave (40%) and steppe Sarmatian (60%), as displayed in Table S5. The sample SAR058, based on $f_3$ statistics, shows affinities to Iron Age Northern and Central European populations, as well as somewhat stronger similarities to Caucasus-associated Alans and steppe Sarmatians. qpAdm modeling indicates three sources: Inner Asian Slab Grave (24%), North Pontic steppe (42%), and Central European (35%). The other two individuals (SAR044, SAR057) resemble the 3rd–4th century Sarmatians, showing stronger affinities to European populations, moderate connections to steppe and Caucasus groups, and minimal similarity to Inner Asian populations. SAR038 is most closely related to Iron Age Scandinavian and Polish populations. qpAdm models support the previously described results. SAR044 can also be modeled as 93% Hungary_LaTene; however, it shows two IBD connections (>16 cM) with previously published Sarmatian burials from Pogorăști (Botoșani, Romania, 1st–2nd century) and Apátfalva–Nagyút dűlő M43, site 43 (4th–5th century). The genetic profile of SAR038 can be modeled primarily from Northern European sources based on qpAdm analysis.

Notably, SAR058 (a 5-year-old boy with Inner Asian ancestry) shows a second-degree relationship with SAR057 (a 50–59-year-old female), whose genetic profile is indistinguishable from that of the 3rd–5th century Sarmatians. This relationship may indicate admixture between local Sarmatians and incoming Hunnic-period populations from the east.

Overall, these results support the persistence of Sarmatian populations into the Hunnic period, in contrast to earlier interpretations suggesting their displacement in the Tisza region (4). The single sample from the Maglód 1 site (SAR001, grave 1068, a 16–18-year-old female, 5th century) appears as an outlier with a North/West European genetic background (PCA). Its genetic composition resembles that of the Northern-affiliated SAR038 individual from Üllő, Site 5: East/Inner Asian and Iranian components are absent, while a component maximized in Steppe_Yamnaya as well as Northwestern European Bronze and Iron Age populations is present at 72%. In supervised ADMIXTURE, Inner Asian and Iranian components are absent, the southern (ITA_Sic_IA) component is minimal, and the Baltic component is slightly elevated. $f_3$ statistics indicate strongest affinities to Northern Iron Age populations (Scandinavian, Baltic, Polish) and to the Chernyakhiv_1 group (3). The best-fitting qpAdm model suggests predominantly Northern European ancestry (69%) with a secondary Central European component (31%). This individual is genetically distinct from both eastern Sarmatian and Hunnic-period groups.

The three individuals from the Ecser 6 site display the most eastern genetic profiles among the analyzed samples (Fig. 2a). These individuals represent all known 5th-century graves from this site and form a family unit: a mother (SAR004, 30–40-year-old female, grave 2465) and her two children (SAR003, a 3–4-year-old boy; SAR005, a 6–8-year-old girl, graves 1527 and 2492). The mother and daughter were buried next to each other, although the mother’s grave had been disturbed. ADMIXTURE and $f_3$ analyses clearly indicate that these individuals do not derive from local Iron Age populations (or do not share the genetic profile with them), but originate from East/Inner Asia (Fig. 2), with dominant eastern components. qpAdm modeling identifies Inner Asian Slab Grave and steppe Sarmatian populations as sources (Table S5, Fig. 3). For SAR004, these proportions are 87% and 13%, respectively, while in the offspring (SAR003, SAR005) the Inner Asian component is reduced to approximately 57%, with the steppe-related component increasing to 43%. In supervised ADMIXTURE (K = 6), the children display Steppe Sarmatian and Iron Age Iranian components that are entirely absent in the mother, supporting the presence of a steppe-derived paternal lineage. SAR005 shows numerous IBD connections (>12 cM) with Mongolian Xiongnu and Iron Age eastern Kazakh populations, including a close connection (>16 cM) to a Mongolia_Tuv_Xiongnu individual (Atsyn-Am) (5), as well as several Avar-period individuals from the Carpathian Basin (see Table S6).

The analyzed 5th-century samples from the Üllő, Site 9 are the most genetically diverse. The three individuals occupy markedly different positions in PCA space, ranging from Northern Europe (SAR063, grave 839, adult female) through Central/Eastern Europe (SAR059, grave 191, a 50–70-year-old male) to the Near East/Caucasus (SAR060, grave 793, a 30–60-year-old male). SAR063 resembles the other Northern-affiliated individuals: unsupervised ADMIXTURE shows no East/Inner Asian or Iranian components, while a component typical of Northwestern European Bronze and Iron Age populations reaches 79% (Table S2). In supervised ADMIXTURE, Inner Asian and southern (ITA_Sic_IA) components are absent, the Iranian component is minimal, and the Baltic component is slightly elevated (Table S3). $f_3$ statistics indicate the strongest affinity to Polish Iron Age populations, and qpAdm models suggest 90–100% Northern European ancestry (Tables S4, S5).

SAR059 shows a genetic profile similar to the Sarmatian samples from the 3rd–4th century cemeteries (Ecser, Site 7 and Üllő, Site 5), with IBD links connecting it to these sites (Table S6). It also shares two IBD connections (>12 cM) with previously published Sarmatian cemeteries (Füzesabony–Kastélydűlő and Tiszavalk (1)). ADMIXTURE and $f_3$ analyses likewise indicate Sarmatian affinity, while qpAdm models suggest approximately 65% Pontic steppe and 35% Central European ancestry.

SAR060 represents one of the most distinct outliers within the studied Hunnic-period population, projecting in PCA toward Caucasus/Near Eastern populations. ADMIXTURE analyses indicate more than 50% Iron Age Iranian ancestry, and qpAdm modeling suggests up to 80% ancestry from an Iron Age Iranian (Hasanlu) population. hapROH analysis revealed long runs of homozygosity, indicating a very close parental relationship (approximately third-degree relatives, e.g., cousins; sum_roh>20 = 154.8 cM). SAR060 derives from grave 793, a well-known and characteristic partially skinned horse burial with Hunnic-period grave goods. The Near Eastern genetic affinity of this individual is notable, as the archaeological context suggests steppe/Inner Asian connections (1). Interestingly, graves SAR060 and SAR063 were located only about 30 meters apart, yet their genetic backgrounds differ markedly.

### 4. Radiocarbon Analyses

Radiocarbon ($^{14}C$) analyses were performed on individuals that were difficult to classify archaeologically due to the absence of associated grave goods. The results reveal a remarkably uniform pattern, with the samples dating to the early 5th century CE.

| *Sample ID* | *Sample type* | *Collagen content (%)* | *Measurement ID* | *Conventional 14C Age ± 1s (BP)* | *Calibrated age range 2s (CE) start-end* | | *Modelled age range 2s (CE) start-end* | | *Median (CE)* |
|---|---|---|---|---|---|---|---|---|---|
| *SAR007* | *rib* | *16.2* | *DeA-55282* | *1729 ± 16* | *252* | *403* | *339* | *407* | *378* |
| *SAR014* | *rib* | *19.1* | *DeA-55283* | *1699 ± 17* | *260* | *412* | *352* | *412* | *387* |
| *SAR027* | *rib* | *16.2* | *DeA-55284* | *1690 ± 17* | *261* | *415* | *353* | *414* | *389* |
| *SAR028* | *ppls* | *18.9* | *DeA-55285* | *1686 ± 17* | *262* | *416* | *355* | *415* | *390* |
| *SAR031/1* | *rib* | *18.2* | *DeA-55286* | *1708 ± 22* | *258* | *408* | *346* | *410* | *384* |
| *SAR031/2* | *ppls* | *18.0* | *DeA-55289* | *1712 ± 30* | | | | | |
| *SAR032* | *rib* | *17.3* | *DeA-55290* | *1708 ± 18* | *258* | *409* | *346* | *410* | *385* |
| *SAR036* | *rib* | *15.7* | *DeA-55291* | *1639 ± 19* | *383* | *535* | *372* | *432* | *409* |
| *SAR038* | *rib* | *18.0* | *DeA-55292* | *1659 ± 17* | *264* | *433* | *366* | *424* | *403* |

*Table 1: Results of the radiocarbon measurements of the selected samples. The ranges of the calibrated and the modelled ranges, in addition, the median values of the modelled ranges are also provided. SAR31/1 and SAR31/2 dates are combined by the R_Combibe constraint of the online program OxCal4.4.4.*

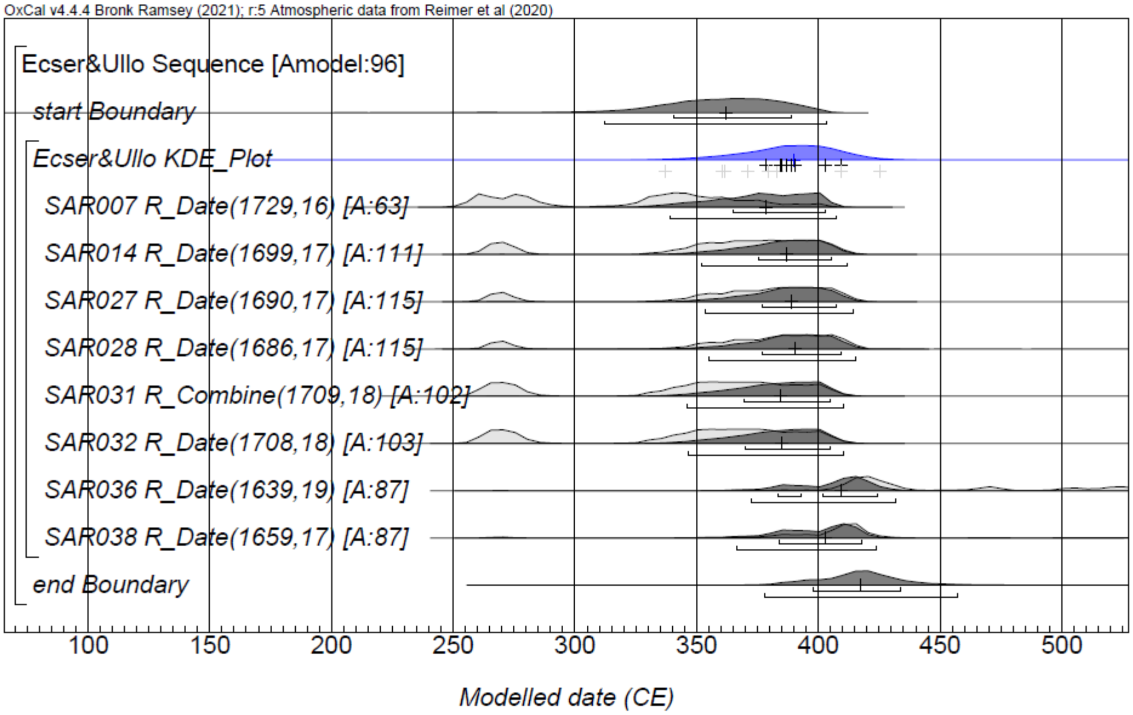

*Figure S2: Chronological model of the Ecser and Üllő sites, using OxCal v.4.4.4 and IntCal2020. Index A model suggests a perfect agreement between the distributions of the calibrated and modelled ages (pale grey and dark grey, respectively).*

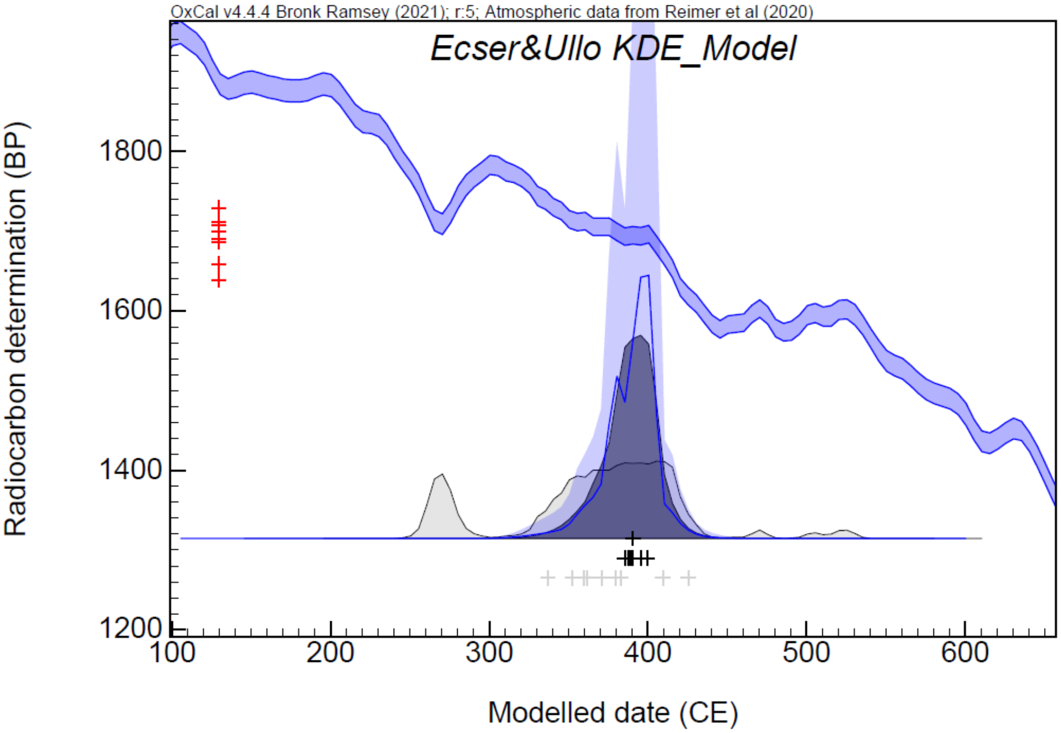

*Figure S3: KDE model of the nine radiocarbon dates from the Ecser and Üllő sites, using OxCal v.4.4.4 and IntCal2020*

### 5. Supplementary Figures

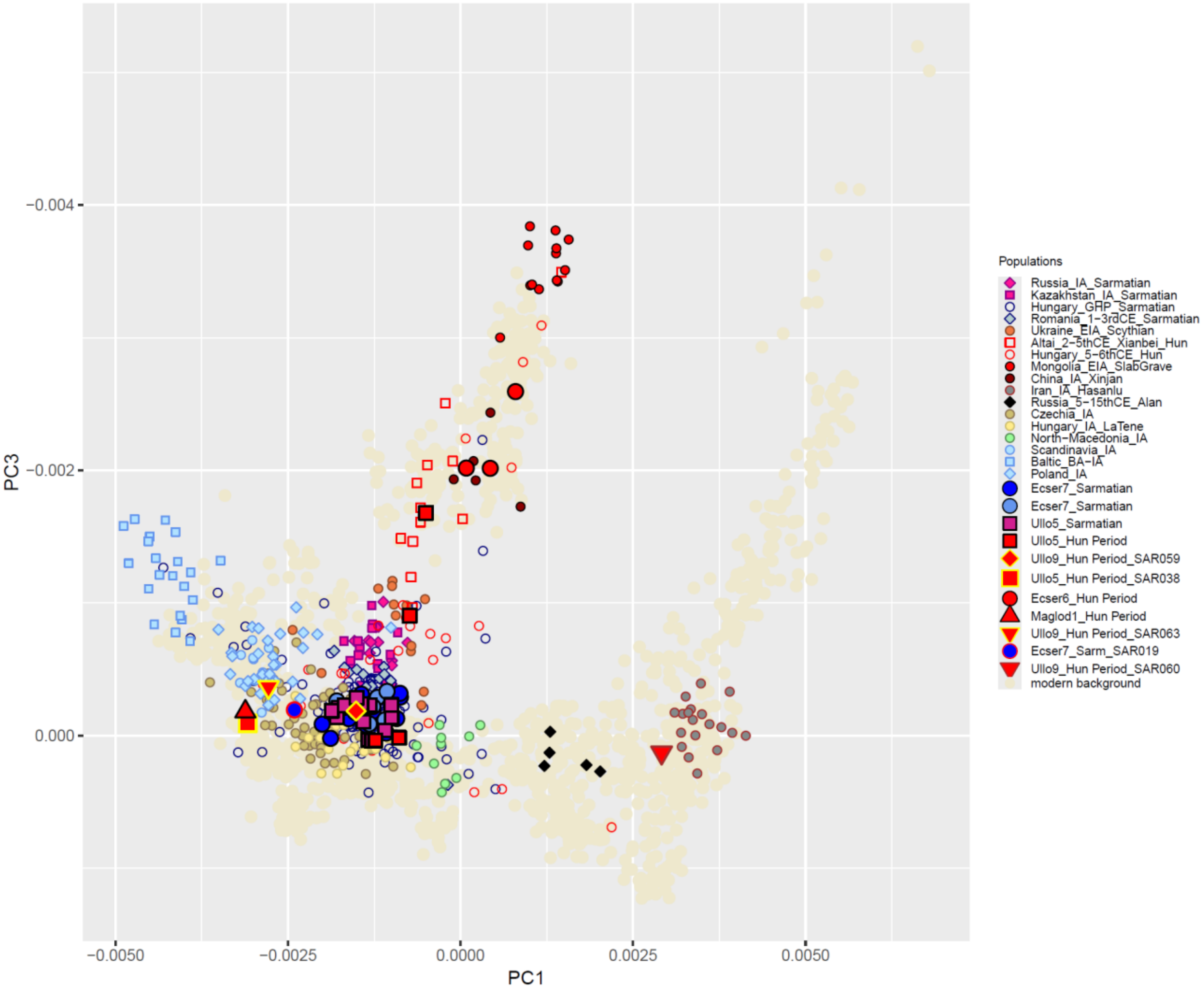

*Figure S4. PCA plot with the investigated Sarmatian samples and other European and Asian populations from the Iron Age to Hunnic period (calculated based on the European background, PC1-PC3)*

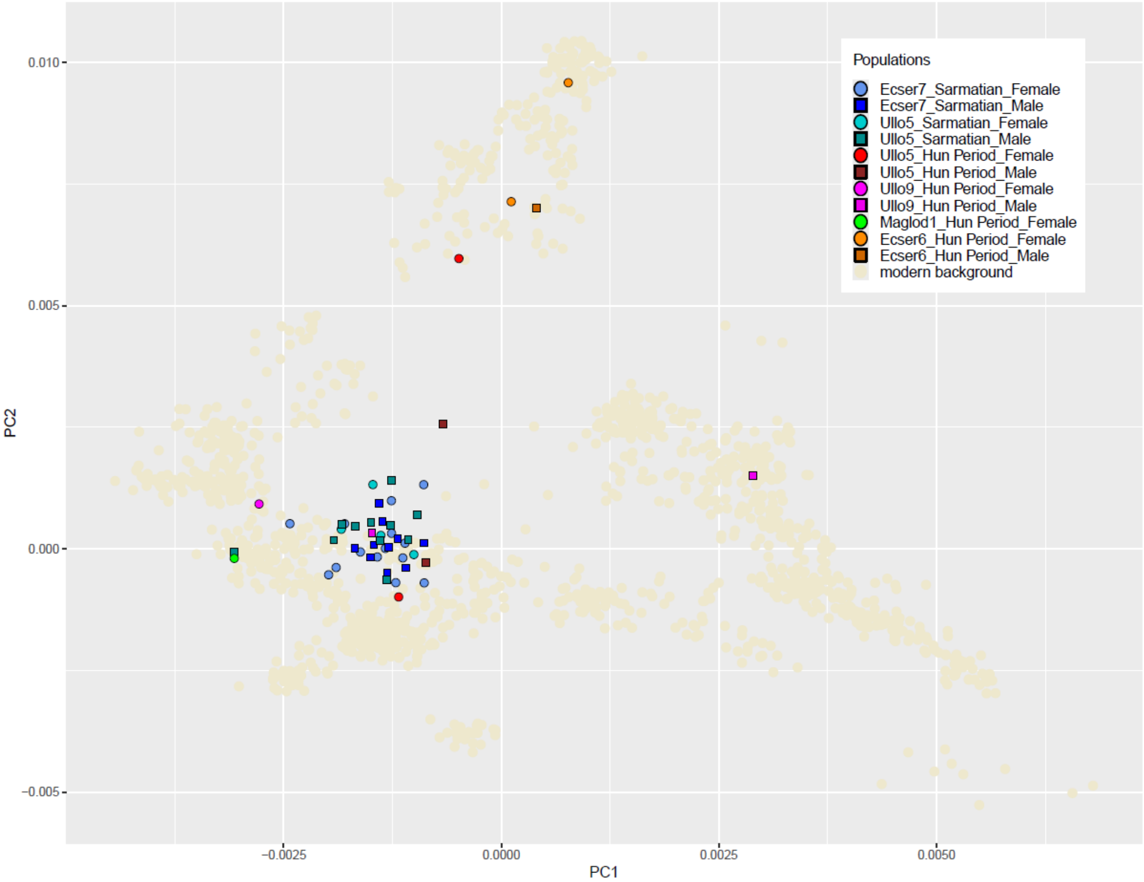

*Figure S5. PCA plot with the investigated Sarmatian samples (calculated based on the European background, PC1-PC2).*

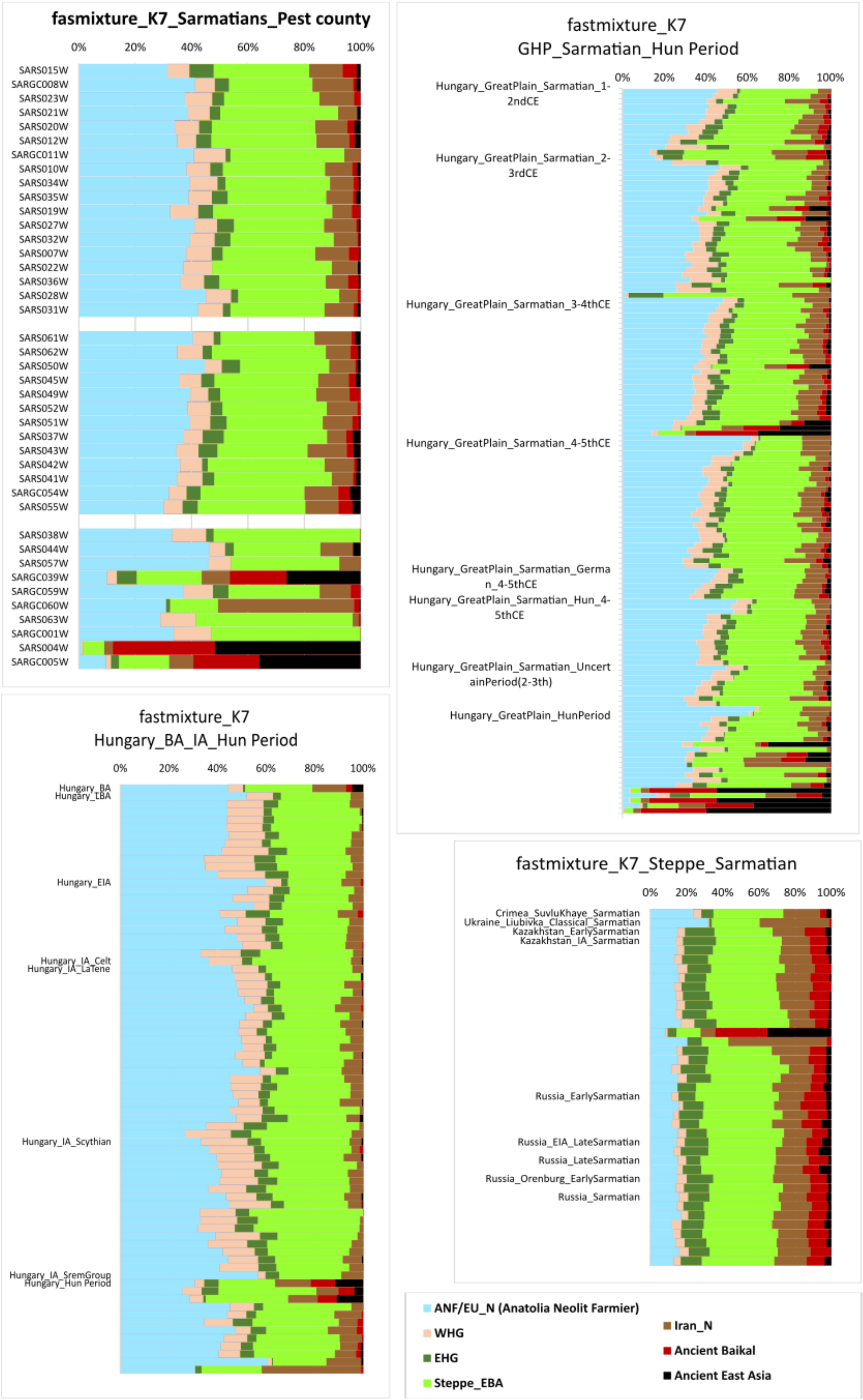

*Fig. S6 Fastmixture_K7: Sarmatian from Pest county, Sarmatian from Steppe (Kazakhstan, Russia, Ukraine), GHP_Sarmatian* (3)*, Local population from Hungary: Bronze Age, Iron Age.*

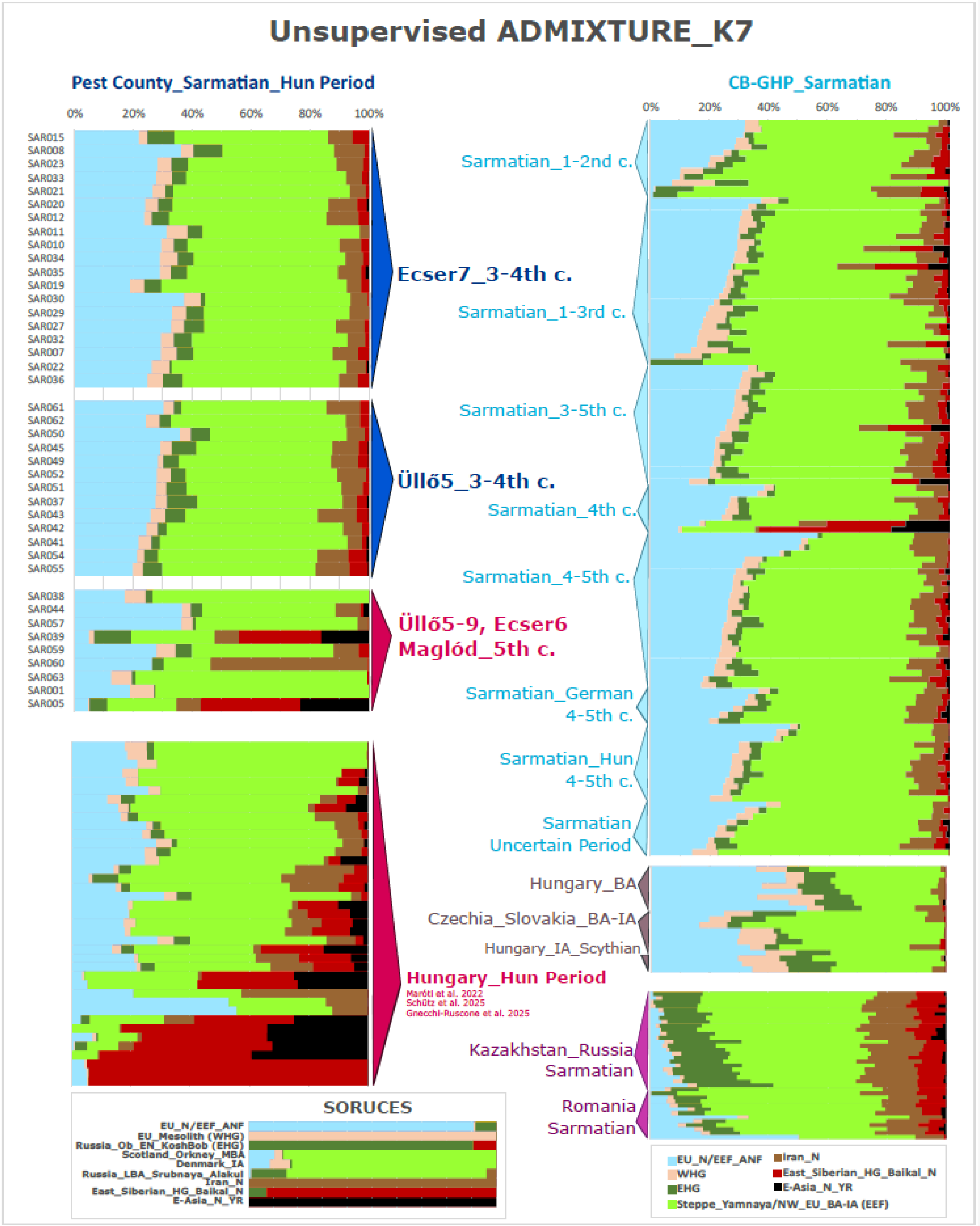

*Figure S7. Unsupervised Admixture_K7, Sarmatians, Hunnic period individuals and local populations.*

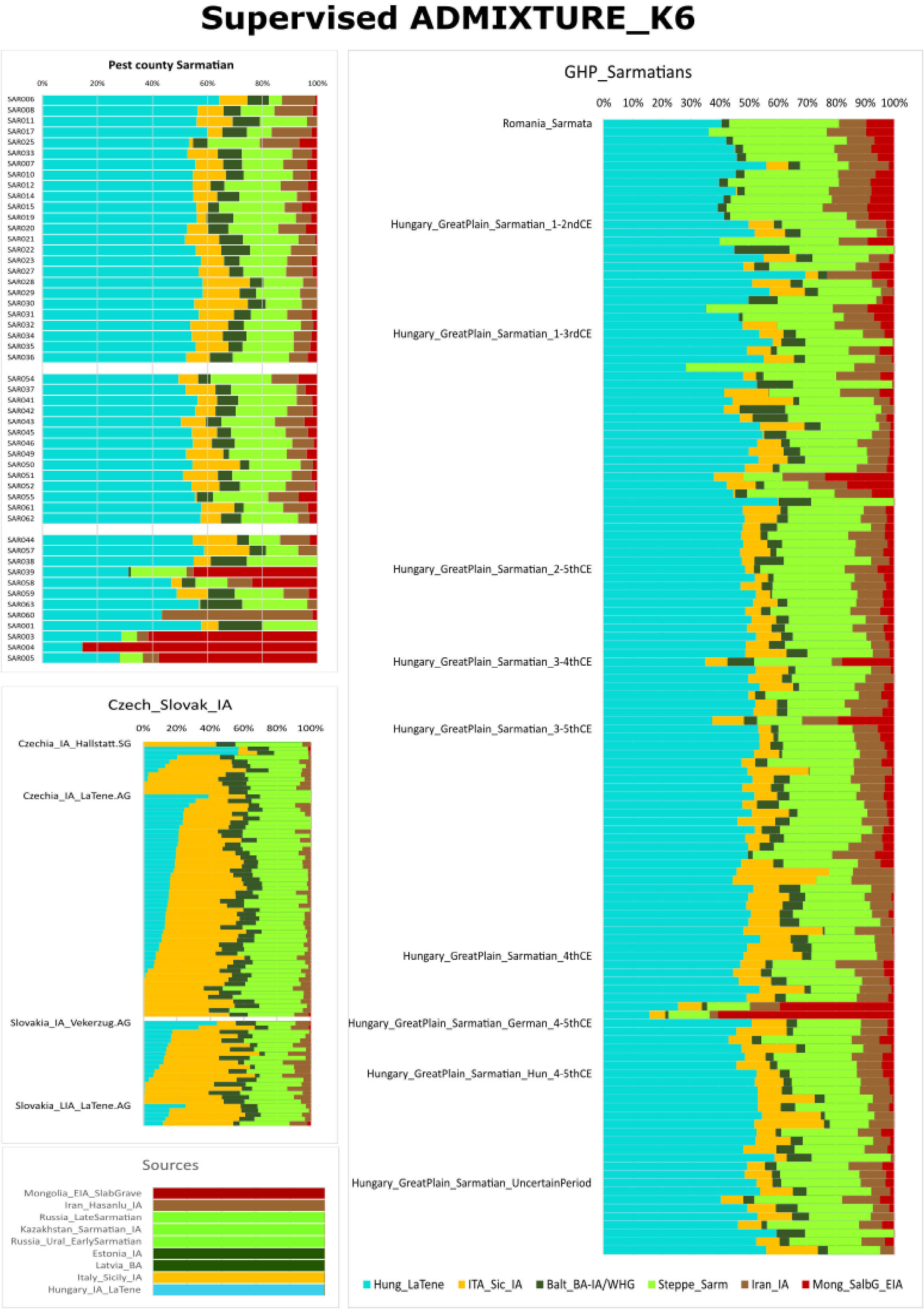

*Figure S8: Supervised ADMIXTURE_K6, Sarmatians, Hunnic period individuals and local populations.*

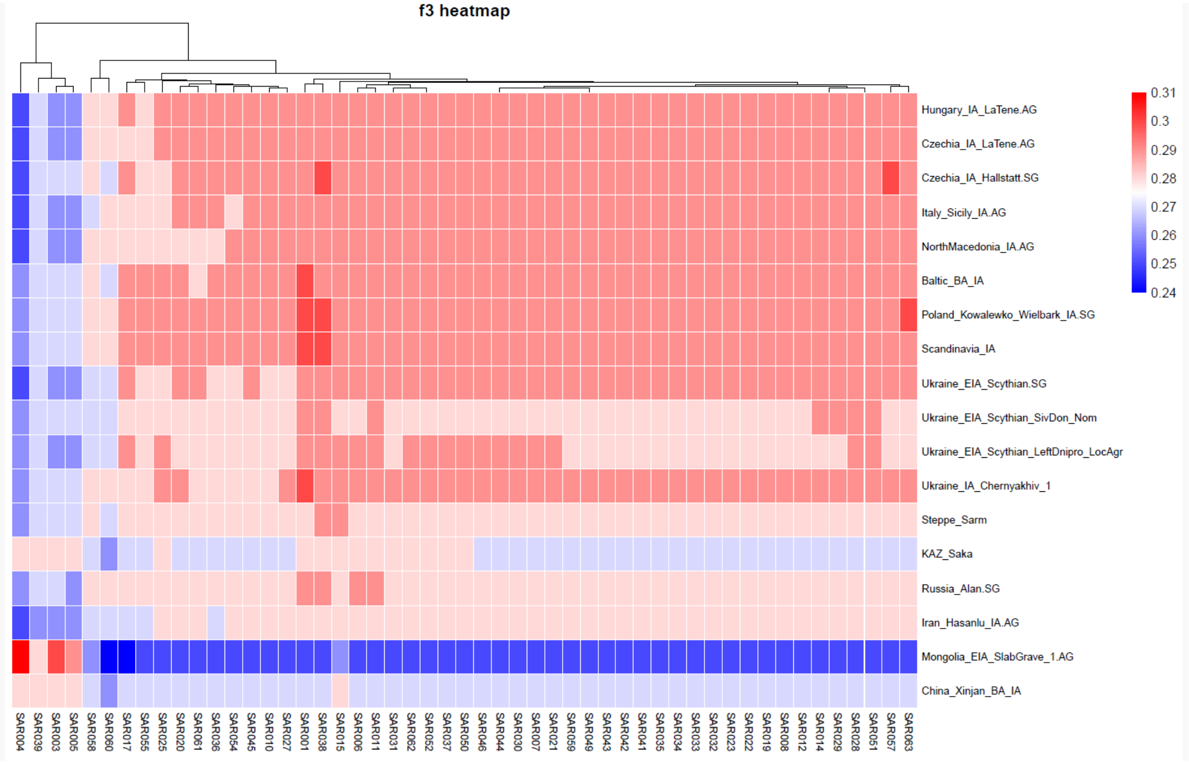

*Figure S9: Heatmap and clustering from outgroup $f_3$ values (model form: Target (SAR), Test, Outgroup). Plotted based on Table S5.*

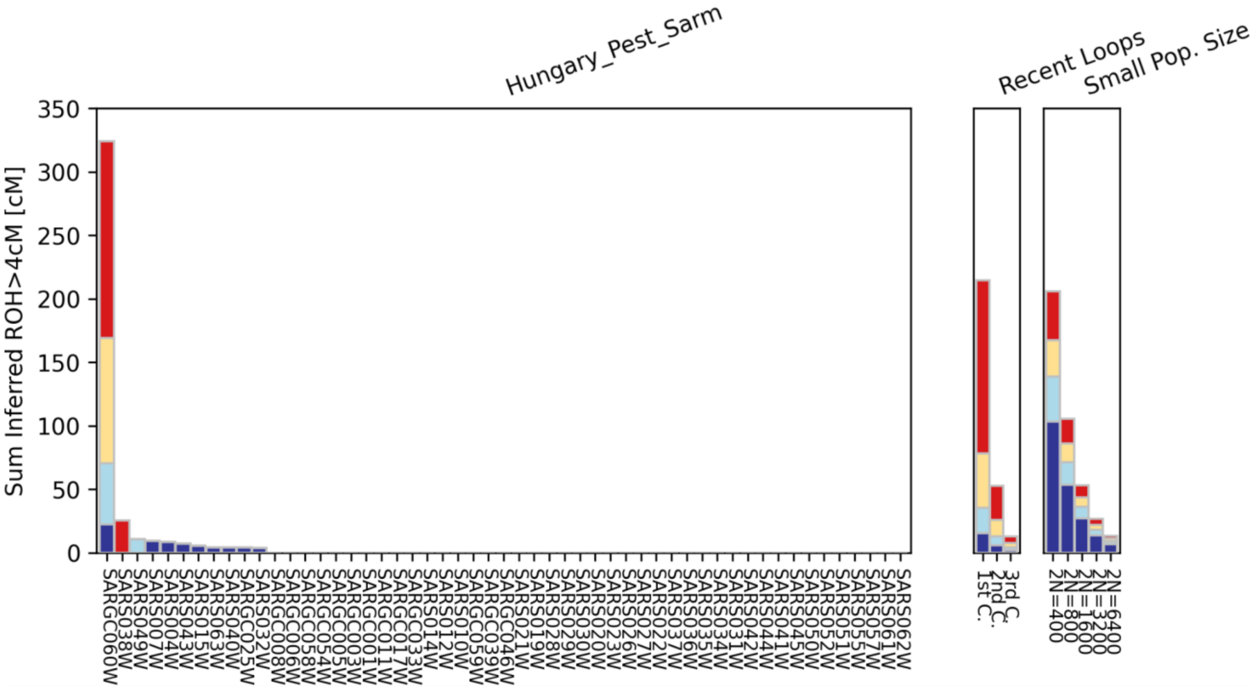

*Figure S10. Runs of homozygosity (hapROH) results (details are seen in Table S9).*

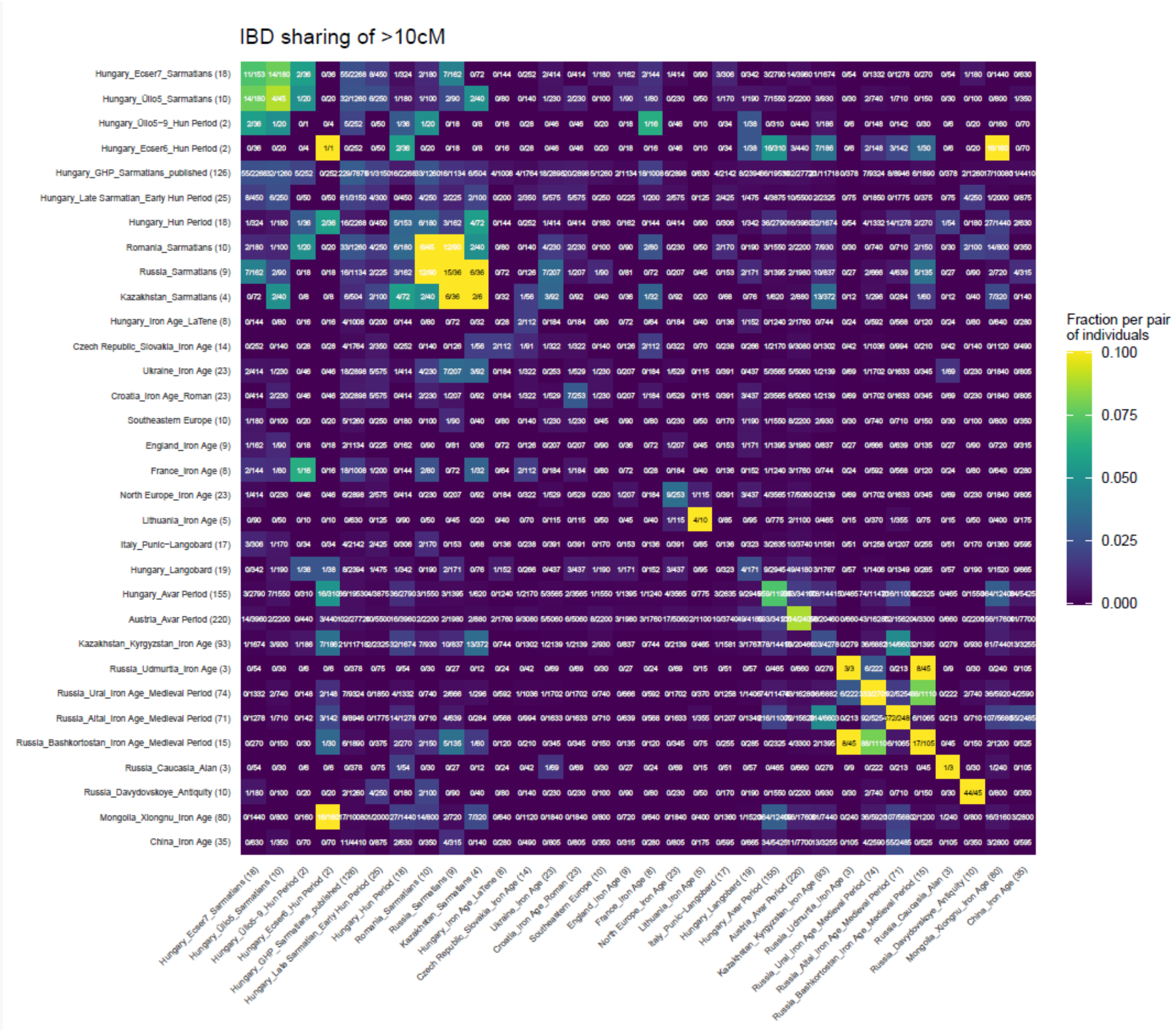

IBD sharing of >10cM
Hungary_Ecser7_Sarmatians (18) 11/153 14/180 2/36 0/36 55/2268 8/450 1/324 2/180 7/162 0/72 0/144 0/252 2/414 0/414 1/180 1/162 2/144 1/414 0/90 3/306 0/342 3/2790 14/3960 1/1674 0/54 0/1332 0/1278 0/270 0/54 1/180 0/1440 0/630
Hungary_Üllo5_Sarmatians (10) 14/180 4/45 1/20 0/20 32/1260 6/250 1/180 1/100 2/90 2/40 0/80 0/140 1/230 2/230 0/100 1/90 1/80 0/230 0/50 1/170 1/190 7/1550 2/2200 3/930 0/30 2/740 1/710 0/150 0/30 0/100 0/800 1/350
Hungary_Üllo5-9_Hun Period (2) 2/36 1/20 0/1 0/4 5/252 0/50 1/36 1/20 0/18 0/8 0/16 0/28 0/46 0/46 0/20 0/18 1/16 0/46 0/10 0/34 1/38 0/310 0/440 1/186 0/6 0/148 0/142 0/30 0/6 0/20 0/160 0/70
Hungary_Ecser6_Hun Period (2) 0/36 0/20 0/4 1/1 0/252 0/50 2/36 0/20 0/18 0/8 0/16 0/28 0/46 0/46 0/20 0/18 0/16 0/46 0/10 0/34 1/38 16/310 3/440 7/186 0/6 2/148 3/142 1/30 0/6 0/20 16/160 0/70
Hungary_GHP_Sarmatians_published (126) 55/2268 32/1260 5/252 0/252 229/7875 61/3150 16/2268 33/1260 16/1134 6/504 4/1008 4/1764 18/2898 20/2898 5/1260 2/1134 18/1008 6/2898 0/630 4/2142 8/2394 66/19530 102/27720 21/11718 0/378 7/9324 8/8946 6/1890 0/378 2/1260 17/10080 11/4410
Hungary_Late Sarmatian_Early Hun Period (25) 8/450 6/250 0/50 0/50 61/3150 4/300 0/450 4/250 2/225 2/100 0/200 2/350 5/575 5/575 0/250 0/225 1/200 2/575 0/125 2/425 1/475 4/3875 10/5500 2/2325 0/75 0/1850 0/1775 0/375 0/75 4/250 1/2000 0/875
Hungary_Hun Period (18) 1/324 1/180 1/36 2/36 16/2268 0/450 5/153 6/180 3/162 4/72 0/144 0/252 1/414 0/414 0/180 0/162 0/144 0/414 0/90 0/306 1/342 36/2790 16/3960 32/1674 0/54 4/1332 14/1278 2/270 1/54 0/180 27/1440 2/630
Romania_Sarmatians (10) 2/180 1/100 1/20 0/20 33/1260 4/250 6/180 6/45 12/90 2/40 0/80 0/140 4/230 2/230 0/100 0/90 2/80 0/230 0/50 2/170 0/190 3/1550 2/2200 7/930 0/30 0/740 0/710 2/150 0/30 2/100 14/800 0/350
Russia_Sarmatians (9) 7/162 2/90 0/18 0/18 16/1134 2/225 3/162 12/90 15/36 6/36 0/72 0/126 7/207 1/207 1/90 0/81 0/72 0/207 0/45 0/153 2/171 3/1395 2/1980 10/837 0/27 2/666 4/639 5/135 0/27 0/90 2/720 4/315
Kazakhstan_Sarmatians (4) 0/72 2/40 0/8 0/8 6/504 2/100 4/72 2/40 6/36 2/6 0/32 1/56 3/92 0/92 0/40 0/36 1/32 0/92 0/20 0/68 0/76 1/620 2/880 13/372 0/12 1/296 0/284 1/60 0/12 0/40 7/320 0/140
Hungary_Iron Age_LaTene (8) 0/144 0/80 0/16 0/16 4/1008 0/200 0/144 0/80 0/72 0/32 0/28 2/112 0/184 0/184 0/80 0/72 0/64 0/184 0/40 0/136 1/152 0/1240 2/1760 0/744 0/24 0/592 0/568 0/120 0/24 0/80 0/640 0/280
Czech Republic_Slovakia_Iron Age (14) 0/252 0/140 0/28 0/28 4/1764 2/350 0/252 0/140 0/126 1/56 2/112 1/91 1/322 1/322 0/140 0/126 2/112 0/322 0/70 0/238 0/266 1/2170 9/3080 0/1302 0/42 1/1036 0/994 0/210 0/42 0/140 0/1120 0/490
Ukraine_Iron Age (23) 2/414 1/230 0/46 0/46 18/2898 5/575 1/414 4/230 7/207 3/92 0/184 1/322 0/253 1/529 1/230 0/207 0/184 1/529 0/115 0/391 0/437 5/3565 5/5060 1/2139 0/69 1/1702 0/1633 0/345 1/69 0/230 0/1840 0/805
Croatia_Iron Age_Roman (23) 0/414 2/230 0/46 0/46 20/2898 5/575 0/414 2/230 1/207 0/92 0/184 1/322 1/529 7/253 1/230 0/207 1/184 0/529 0/115 0/391 3/437 2/3565 6/5060 1/2139 0/69 0/1702 0/1633 0/345 0/69 0/230 0/1840 0/805
Southeastern Europe (10) 1/180 0/100 0/20 0/20 5/1260 0/250 0/180 0/100 1/90 0/40 0/80 0/140 1/230 1/230 0/45 0/90 0/80 0/230 0/50 0/170 1/190 1/1550 8/2200 2/930 0/30 0/740 0/710 0/150 0/30 0/100 0/800 0/350
England_Iron Age (9) 1/162 1/90 0/18 0/18 2/1134 0/225 0/162 0/90 0/81 0/36 0/72 0/126 0/207 0/207 0/90 0/36 0/72 1/207 0/45 0/153 1/171 1/1395 3/1980 0/837 0/27 0/666 0/639 0/135 0/27 0/90 0/720 0/315
France_Iron Age (8) 2/144 1/80 1/16 0/16 18/1008 1/200 0/144 2/80 0/72 1/32 0/64 2/112 0/184 1/184 0/80 0/72 0/28 0/184 0/40 0/136 0/152 1/1240 3/1760 0/744 0/24 0/592 0/568 0/120 0/24 0/80 0/640 0/280
North Europe_Iron Age (23) 1/414 0/230 0/46 0/46 6/2898 2/575 0/414 0/230 0/207 0/92 0/184 0/322 1/529 0/529 0/230 1/207 0/184 9/253 1/115 0/391 3/437 4/3565 17/5060 0/2139 0/69 0/1702 0/1633 0/345 0/69 0/230 0/1840 0/805
Lithuania_Iron Age (5) 0/90 0/50 0/10 0/10 0/630 0/125 0/90 0/50 0/45 0/20 0/40 0/70 0/115 0/115 0/50 0/45 0/40 1/115 4/10 0/85 0/95 0/775 2/1100 0/465 0/15 0/370 1/355 0/75 0/15 0/50 0/400 0/175
Italy_Punic-Langobard (17) 3/306 1/170 0/34 0/34 4/2142 2/425 0/306 2/170 0/153 0/68 0/136 0/238 0/391 0/391 0/170 0/153 0/136 0/391 0/85 0/136 0/323 3/2635 10/3740 1/1581 0/51 0/1258 0/1207 0/255 0/51 0/170 0/1360 0/595
Hungary_Langobard (19) 0/342 1/190 1/38 1/38 8/2394 1/475 1/342 0/190 2/171 0/76 1/152 0/266 0/437 3/437 1/190 1/171 0/152 3/437 0/95 0/323 4/171 9/2945 49/4180 3/1767 0/57 1/1406 0/1349 0/285 0/57 0/190 1/1520 0/665
Hungary_Avar Period (155) 3/2790 7/1550 0/310 16/310 66/19530 4/3875 36/2790 3/1550 3/1395 1/620 0/1240 1/2170 5/3565 2/3565 1/1550 1/1395 1/1240 4/3565 0/775 3/2635 9/2945 593/34100 178/14415 0/465 74/11470 216/11005 0/2325 0/465 0/1550 364/12400 34/5425
Austria_Avar Period (220) 14/3960 2/2200 0/440 3/440 102/27720 10/5500 16/3960 2/2200 2/1980 2/880 2/1760 9/3080 5/5060 6/5060 8/2200 3/1980 3/1760 17/5060 2/1100 10/3740 49/4180 593/34100 58/20460 0/660 43/16280 72/15620 4/3300 0/660 0/2200 156/17600 11/7700
Kazakhstan_Kyrgyzstan_Iron Age (93) 1/1674 3/930 1/186 7/186 21/11718 2/2325 32/1674 7/930 10/837 13/372 0/744 0/1302 1/2139 1/2139 2/930 0/837 0/744 0/2139 0/465 1/1581 3/1767 178/14415 58/20460 103/4278 0/279 36/6882 314/6603 2/1395 0/279 0/930 61/7440 13/3255
Russia_Udmurtia_Iron Age (3) 0/54 0/30 0/6 0/6 0/378 0/75 0/54 0/30 0/27 0/12 0/24 0/42 0/69 0/69 0/30 0/27 0/24 0/69 0/15 0/51 0/57 0/465 0/660 0/279 3/3 6/222 0/213 8/45 0/9 0/30 0/240 0/105
Russia_Ural_Iron Age_Medieval Period (74) 0/1332 2/740 0/148 2/148 7/9324 0/1850 4/1332 0/740 2/666 1/296 0/592 1/1036 1/1702 0/1702 0/740 0/666 0/592 0/1702 0/370 0/1258 1/1406 74/11470 43/16280 36/6882 6/222 333/2701 92/5254 88/1110 0/222 2/740 36/5920 4/2590
Russia_Altai_Iron Age_Medieval Period (71) 0/1278 1/710 0/142 3/142 8/8946 0/1775 14/1278 0/710 4/639 0/284 0/568 0/994 0/1633 0/1633 0/710 0/639 0/568 0/1633 1/355 0/1207 0/1349 216/11005 72/15620 314/6603 0/213 92/5254 572/2485 6/1065 0/213 0/710 107/5680 55/2485
Russia_Bashkortostan_Iron Age_Medieval Period (15) 0/270 0/150 0/30 1/30 6/1890 0/375 2/270 2/150 5/135 1/60 0/120 0/210 0/345 0/345 0/150 0/135 0/120 0/345 0/75 0/255 0/285 0/2325 4/3300 2/1395 8/45 88/1110 6/1065 17/105 0/45 0/150 2/1200 0/525
Russia_Caucasia_Alan (3) 0/54 0/30 0/6 0/6 0/378 0/75 1/54 0/30 0/27 0/12 0/24 0/42 1/69 0/69 0/30 0/27 0/24 0/69 0/15 0/51 0/57 0/465 0/660 0/279 0/9 0/222 0/213 0/45 1/3 0/30 1/240 0/105
Russia_Davydovskoye_Antiquity (10) 1/180 0/100 0/20 0/20 2/1260 4/250 0/180 2/100 0/90 0/40 0/80 0/140 0/230 0/230 0/100 0/90 0/80 0/230 0/50 0/170 0/190 0/1550 0/2200 0/930 0/30 2/740 0/710 0/150 0/30 44/45 0/800 0/350
Mongolia_Xiongnu_Iron Age (80) 0/1440 0/800 0/160 16/160 17/10080 1/2000 27/1440 14/800 2/720 7/320 0/640 0/1120 0/1840 0/1840 0/800 0/720 0/640 0/1840 0/400 0/1360 1/1520 364/12400 156/17600 61/7440 0/240 36/5920 107/5680 2/1200 1/240 0/800 16/3160 3/2800
China_Iron Age (35) 0/630 1/350 0/70 0/70 11/4410 0/875 2/630 0/350 4/315 0/140 0/280 0/490 0/805 0/805 0/350 0/315 0/280 0/805 0/175 0/595 0/665 34/5425 11/7700 13/3255 0/105 4/2590 55/2485 0/525 0/105 0/350 3/2800 0/595
Hungary_Ecser7_Sarmatians (18)
Hungary_Üllo5_Sarmatians (10)
Hungary_Üllo5-9_Hun Period (2)
Hungary_Ecser6_Hun Period (2)
Hungary_GHP_Sarmatians_published (126)
Hungary_Late Sarmatian_Early Hun Period (25)
Hungary_Hun Period (18)
Romania_Sarmatians (10)
Russia_Sarmatians (9)
Kazakhstan_Sarmatians (4)
Hungary_Iron Age_LaTene (8)
Czech Republic_Slovakia_Iron Age (14)
Ukraine_Iron Age (23)
Croatia_Iron Age_Roman (23)
Southeastern Europe (10)
England_Iron Age (9)
France_Iron Age (8)
North Europe_Iron Age (23)
Lithuania_Iron Age (5)
Italy_Punic-Langobard (17)
Hungary_Langobard (19)
Hungary_Avar Period (155)
Austria_Avar Period (220)
Kazakhstan_Kyrgyzstan_Iron Age (93)
Russia_Udmurtia_Iron Age (3)
Russia_Ural_Iron Age_Medieval Period (74)
Russia_Altai_Iron Age_Medieval Period (71)
Russia_Bashkortostan_Iron Age_Medieval Period (15)
Russia_Caucasia_Alan (3)
Russia_Davydovskoye_Antiquity (10)
Mongolia_Xiongnu_Iron Age (80)
China_Iron Age (35)
Fraction per pair of individuals
0.100
0.075
0.050
0.025
0.000

a)

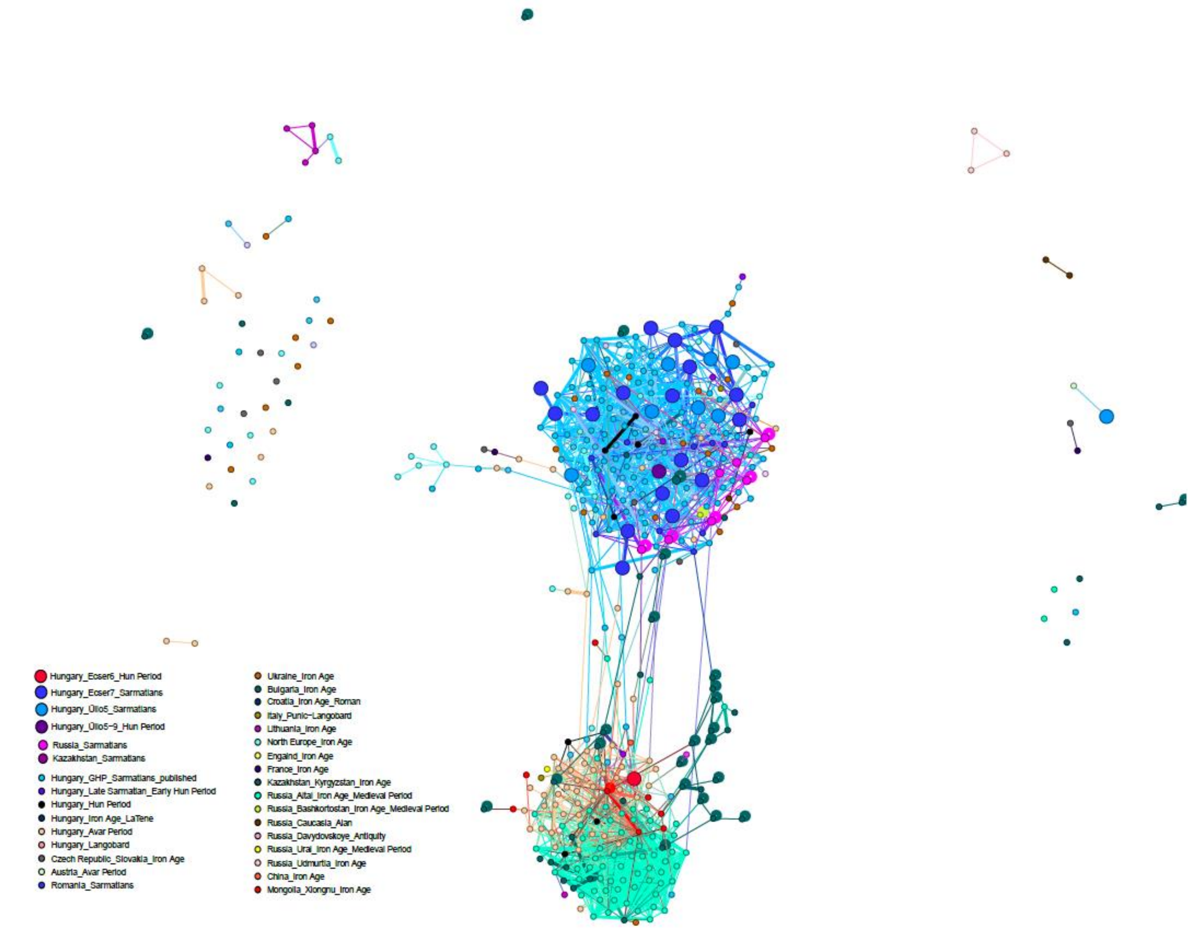

b)

*Fig. S11 Normalized values of IBD connections of the investigated individuals. The matrix contains observed-to-possible ratios of IBD links >10 cM. (Fractions are displayed in Table S8.) (a) IBD network with shogun samples (b).*
